# Patient-derived neuroendocrine tumour organoids reveal apoptotic vulnerabilities targeted by Cabozantinib and Pelcitoclax

**DOI:** 10.64898/2026.12.08.769866

**Authors:** Ziyi Zoey Wang, Justin Kale, Nilakshi Kulathunga, Wiebke Schormann, Phuong Uyen Le, Selin Eda Sagnak, Rusha Chakraborty, Alberto Lens-Pardo, Bingyu B. Li, Alexandra Misura, Tina Khazaee, Rocio Garcia-Carbonero, Calvin Law, Hubert Tsui, Simron Singh, Julie Hallet, David W. Andrews, Iacovos P. Michael

## Abstract

Regression of low-grade, well-differentiated gastroenteropancreatic neuroendocrine tumours (GEP-NETs) remains challenging with current therapies, and therapeutic advancements have been hindered by a lack of robust preclinical models. Here, we established a large-scale, reproducible platform for generating GEP-NET patient-derived organoids (PDOs) that faithfully retain neuroendocrine marker expression and low proliferation rate. Functional drug screening revealed that GEP-NET PDOs are apoptosis-competent and sensitive to BH3-mimetics. Pelcitoclax, a clinically well-tolerated BH3-mimetic, synergised with the standard-of-care agent Cabozantinib to induce robust apoptosis in GEP-NET PDOs. Mechanistically, we show that Cabozantinib lowers the apoptotic threshold of NETs by suppression of MAPK/ERK signalling and upregulation of the BH3-only, pro-apoptotic protein BIM. Together, our findings highlight a novel therapeutic vulnerability of low-grade, well-differentiated GEP-NETs, prompting future clinical studies of combination regimens involving BH3-mimetics.

## Introduction

Neuroendocrine tumours (NETs) are neoplasms arising from endocrine cells with increasing incidence worldwide. Approximately 70% of NETs originate in the gastroenteropancreatic tract (i.e., GEP-NETs), most commonly small bowel and pancreas^1^. Clinically, GEP-NETs display a well-differentiated morphology and are classified as functional or non-functional based on inadequate hormone secretion. In addition, they are stratified into three grades based on proliferative index, indicated by percentage Ki-67 positivity: G1 (<3%), G2 (3–20%), and G3 (>20%)^2^. Although most GEP-NET cases correspond to lower grades (G1/G2), metastatic progression is common and can present in up to 50% of patients at the time of diagnosis, drastically exacerbating prognosis. Indeed, the median survival associated with local and metastatic diseases is 15 and 8 years respectively for small bowel NETs, and 17 and 3 years for pancreatic NETs^3^.

Effective therapeutic management of metastasised low-grade GEP-NETs remains a significant clinical challenge. The majority of current systemic therapies—including multi-tyrosine kinase inhibitors (Sunitinib and Cabozantinib)^4,5^, mTOR pathway inhibitors (Everolimus)^6^, and somatostatin analogues (Octreotide and Lanreotide)^7–9^—all demonstrate modest objective response rates between 10–20%. Radioligand therapy demonstrated an objective response rate of 18% for progressive midgut NETs^10^ and 43% for G2/G3 GEP-NETs^11^. While these therapies facilitate disease stabilisation and symptom control, tumour cells often persist and eventually give rise to recurrent disease. There is thus a pressing need for therapeutic strategies that can lead to objective tumour regression. Identification of novel therapies, however, is complicated by the paucity and limited penetrance of targetable driver mutations in GEP-NETs^12^, as well as a lack of immune cell infiltration, especially in low-grade well-differentiated NETs, precluding the efficacy of immunotherapies^13,14^.

Evasion of apoptosis (i.e., programmed cell death) is a well-characterised cancer hallmark that enables the survival and persistence of tumour cells despite cellular stress^15^. In the context of NETs, downregulation of apoptotic signalling has been implicated in the initial stages of pancreatic NET tumorigenesis and metastasis^16^, and apoptosis inhibitors such as Survivin and XIAP have been identified as negative prognosticators in GEP-NET patients^17,18^. Finally, induction of apoptosis also plays a crucial role in the response to NET therapies such as Sunitinib^19^. The intrinsic pathway of apoptosis is typified by the release of cytochrome c from the mitochondrial intermembrane space into the cytosol, culminating in the activation of caspases that initiate cell death. This process is intricately controlled by the BCL-2 protein family, comprising three main groups: pro-apoptotic or BH3-only (e.g., NOXA, t-BID, BIM, BIK), anti-apoptotic (e.g., BCL-w, BCL-2, BCL-xL, MCL-1), and pore-forming or effector proteins (BAX and BAK). Briefly, BH3-only and anti-apoptotic proteins respectively activate or inhibit the effectors, while concomitantly binding to and exerting antagonistic effects on each other^20^. Over the past two decades, various apoptosis-inducing drugs have been developed and investigated as cancer therapeutics. One class of such agents, termed BH3-mimetics, functions by binding competitively to one or multiple members of the anti-apoptotic BCL-2 family, thereby removing the blockade on pro-apoptotic signalling to promote cell death^20^. Whilst most clinical trials of BH3-mimetics so far are in the context of haematological malignancies, recent pre-clinical studies also demonstrate their effectiveness in solid tumours including pulmonary NETs^21^. The therapeutic potential of BH3-mimetics in GEP-NETs, however, remains poorly understood.

To date, a challenge in studying the therapeutic vulnerabilities of GEP-NETs, especially well-differentiated GEP-NETs, has been the lack of an appropriate model system^22–25^. Although a limited number of cell lines have recently been derived from patients with well-differentiated GEP-NETs^22,26,27^, they insufficiently recapitulate the complex and heterogeneous spectrum of GEP-NET clinicopathological manifestations. To overcome these shortcomings, patient-derived tumour organoids (PDOs) have emerged as a viable alternative for modelling various solid tumour types. They are highly reproducible, representative of the original disease biology, and display a three-dimensional structure with tumour cell-secreted extracellular matrix^28–32^. Together, these features facilitate high-throughput and personalised studies of tumour sensitivity to diverse classes of drugs. PDO models of low-grade, well-differentiated GEP-NETs, however, usually demonstrate minimal growth due to the tumour’s non-proliferative nature, resulting in progressively fewer cells recovered after each passage and restricting their long-term expansion^31–33^. As such, a narrow window exists for drug screening whilst ensuring the fidelity of the PDOs to accurately and reliably recapitulate patient response.

Here, we developed an efficient and reproducible method for establishing PDOs from low-grade, well-differentiated GEP-NETs, compatible with high-throughput drug screening. Using this model, we demonstrate that GEP-NETs have an active apoptotic machinery and are susceptible to BH3-mimetic treatment, uncovering a novel therapeutic vulnerability. Furthermore, we show that BH3-mimetics can synergise with current standard-of-care therapies for well-differentiated GEP-NETs, holding promise for future clinical translation.

## Materials & Methods

### Patient sample collection

This study was approved by Sunnybrook Health Sciences Centre’s Research Ethics Committee (Protocol #5514). Informed consent was obtained from patients diagnosed with neuroendocrine tumour and indicated for surgery. Prior to surgery, blood samples were collected for biobanking. Fresh tumour specimens resected were examined by pathological grossing to confirm neuroendocrine tumour. Surplus tissue was placed in DMEM/F12 supplemented with 1x GlutaMAX (Gibco #35050-061) and 1x antibiotic-antimycotic solution (Wisent #450-115-EL) and delivered to the laboratory. Primary tumour(s) and up to four metastatic lesions were collected from each patient.

### GEP-NET tissue processing

Fresh tissues were processed within 2 hours upon receipt. Briefly, the specimen was minced into 1mm^3^ fragments and collected in 10 mL DMEM/F12 supplemented with 1x GlutaMAX, 1x antibiotic-antimycotic, 10 μM Y-27632 (Tocris #1254), 2.5 mg/mL Collagenase II (Worthington #LS004177), and 10μg/mL DNase I (Worthington #LS006333). Tissue fragments were then enzymatically dissociated at 37°C for 2 hours, with manual trituration every 10 minutes using a 10 mL serological pipette. Large tissue fragments that remained after dissociation were discarded, and the suspension was centrifuged at 500 g at room temperature. After removing the supernatant, red blood cells were lysed with 1 mL RBC Lysis Buffer (Thermo #J62990.AK) for 5 minutes at room temperature, and the suspension was centrifuged again. The resulting pellet was resuspended in 3 mL PDO growth media, comprising DMEM/F12 supplemented with 1x GlutaMAX, 1x antibiotic-antimycotic, 10 μM Y-27632, 20ng/mL human EGF (PeproTech #AF-100-15), 10ng/mL basic FGF (PeproTech #100-18B), 1x B27 (Gibco #A35828-01), and 1x N2 (Wisent #305-116-IL). Finally, the suspension was filtered twice through a 35 μm strainer, and the number of cells counted using a Countess 3 FL Automated Cell Counter (Invitrogen #AMQAF2000).

### Organoid culture

The cell suspension was diluted in PDO growth media (composition described above) to a concentration of 1,000 live cells per 40 μL media, which was the volume added to each hydrogel-coated well of the 384-well plate (Revvity #6057302). Following seeding, the plate was centrifuged at 15 G, room temperature for 30 seconds to distribute the cells evenly. PDOs are cultured at 37°C, 5% CO_2_ for up to 6 weeks with weekly media refreshments.

### Bulk RNA sequencing

PDOs were cultured in 6-well plates at a density of 30,000–100,000 cells per well for 1 or 3 weeks without drug treatment, or cultured for 2–3 weeks then treated with DMSO or 15 μM Cabozantinib for 24 hours. RNA was isolated from cultured PDOs using the miRNeasy Mini kit (Qiagen) and total RNA-seq was performed at Admera Health, NJ, USA. RNA integrity was verified using the Agilent TapeStation system. Samples were prepared using the KAPA RNA HyperPrep Kit with RiboErase (HMR) and sequenced with the Illumina NovaSeq X Plus platform to generate 2 x 150-bp paired-end reads per sample. Reads were mapped to the hg38 human reference genome using STAR and counted using HTSeq. Normalised expression levels (Log2 counts per million) were derived using the Trimmed Mean of M-values method in the *EdgeR* R package^34^.

Principal component analysis was performed with the *stats* R package^35^. Differential expression analysis was performed using *DESeq2*^36^ with a cutoff of Log2FoldChange >1 or <-1 and Benjamini-Hochberg adjusted p value <0.05. Gene set enrichment analysis was performed using *clusterProfiler*^37^ with reference gene sets from MSigDB^38^. Estimated cell type proportions were derived using the TIMER3 tool^39^ with the EPIC algorithm^40^. Results were visualised using the *ggplot2* package in R^41^.

### PDO clearing and immunostaining

PDOs were fixed with 4% paraformaldehyde for 15 minutes at 37°C and subsequently washed with phosphate buffered saline (PBS). Antibodies were diluted in 0.6 μM DAPI (4′,6-diamidino-2-phenylindole) (Invitrogen #D21490) containing organoid IF buffer described by Mai *et al*.^42^, containing 3% bovine serum albumin (BSA), 10% CHAPS, 2% Triton X-100, 1% glycine, and 1% 2,6-Di-O-methyl-beta-cyclodextrin. PDOs were incubated with the antibodies over 48 hours at 4°C. The following antibodies were used: SSTR2 (Abcam #ab134152, 1:200), INSM1 (Santa Cruz #sc-271408, 1:100), Chromagranin A (Novus Biologicals #NBP2-32956, 1:200), Ki-67 (Cell Signalling Technology #9129, 1:250), MCL-1 (Cell Signalling Technologies #88169S, 1:100), cleaved Caspase-3 (Cell Signalling Technologies #9602, 1:50), cleaved PARP (Cell Signalling Technologies #6987S, 1:50). Before the secondary antibody was applied, PDOs were washed with 1 x PBS several times over 6 hours at room temperature. Fluorescence conjugated secondary antibodies (Thermo Fisher #A32728, A11034, and A11011; 1:600) were also diluted in organoid IF buffer. After removing secondary antibody by washing with PBS, organoids were sequentially incubated with increasing CUBIC R (TCI America™) concentrations up to 100% over 60 min. All image z-stacks were acquired on the Phenix Opera imaging system (Revvity) with a 40xW objective with 2 μm increment in Z.

### Western blotting

PDOs were cultured in 6-well plates for 3 weeks without treatment, or for 1 week and treated with BH3-mimetics or GEP-NET standard-of-care. PDOs were washed twice with cold PBS and lysed with RIPA Buffer (Thermo Fisher #89901) supplemented with protease inhibitor (Roche #11836170001) and phosphatase inhibitor (Roche #4906845001). Protein concentration was measured with the Pierce BCA Protein Assay Kit (Thermo Fisher #23227). Electrophoresis was performed with Novex 4–20% Tris-Glycine Gels (Thermo Fisher #XP04200) in 1x TG-SDS Buffer (Wisent #811-570FL), and protein was transferred onto Immobilon-FL PVDF Membranes with 0.45 μm pore size (Millipore #IPFL00010). Membranes were blocked with 5% bovine serum albumin (BSA) (Wisent #800-095AG) before incubating with primary antibodies overnight at 4°C. The following antibodies were used: BCL-2 (Cell Signalling Technologies #3498; 1:1000), BCL-xL (Cell Signalling Technologies #2764; 1:1000), MCL-1 (Cell Signalling Technologies #94296; 1:1000), BIM (Cell Signalling Technologies #2933; 1:500), BAX (Cell Signalling Technologies #2772; 1:1000), BAK (Cell

Signalling Technologies #3814; 1:1000), PARP (Cell Signalling Technologies #9542; 1:1000), ERK (Cell Signalling Technologies #4696; 1:500), p-ERK (Cell Signalling Technologies #4370; 1:500), FAK (Cell Signalling Technologies #62220; 1:500), p-FAK (Cell Signalling Technologies #3283; 1:500), and β-Actin (Sigma #A5441; 1:10000). Membranes were washed 3 times for 10 minutes each with Tris-buffered saline (Wisent #811-030FL) with 0.1% Tween-20 (Sigma #P2287) before incubating with horseradish peroxidase-conjugated anti-rabbit (Cell Signalling Technologies #7074; 1:3000) or StarBright Blue 520-conjugated anti-mouse (BioRad #12005866; 1:5000) secondary antibodies, or hFAB Rhodamine-conjugated anti-Actin (BioRad #12004164), for 1 hour at room temperature. Images were acquired with the ChemiDoc MP Imaging System (BioRad) and quantified with the ImageLab software (BioRad).

### Drug studies

PDOs were cultured in 384-well plates (Revvity #6057302) for 3–6 weeks before treatment with the following compounds: Navitoclax (Selleck Chemicals #S1001), Pelcitoclax (MedChemExpress #HY-109185), APG-1252-M1 (MedChemExpress #HY-138832), S63845 (Selleck Chemicals #S8383), Cabozantinib (Selleck Chemicals #S1119), Sunitinib (Selleck Chemicals #S7781), Everolimus (Selleck Chemicals #S1120), and Octreotide (Selleck Chemicals #P1017). Drugs were administered twice a week for 1, 2, or 3 weeks. ChromaLive dyes^43^, Hoechst 33342 (ThermoFisher #62249), and purified recombinant Annexin V conjugated with AlexaFluor-647^44^ were added to PDOs at endpoint before imaging.

### High-content imaging and image analysis

Automated high-content imaging was performed using a Phenix Opera imaging system (Revvity) and Harmony High-Content Imaging and Analysis Software (Revvity). An automated imaging workflow was developed using the PresciScan module in Harmony to identify and localise PDOs during an initial 10x magnification scan of the well. Identified organoids were subsequently imaged at 40x magnification across four fluorescence channels: Hoeschst 33342, ChromaLive Red, ChromaLive Yellow and AnnexinV-Alexa647. Fluorescence channels were acquired sequentially, and images were collected as z-stacks with a 2 µm interval between planes. The total number of z-planes acquired was adjusted according to PDO size.

Image segmentation and feature extraction were performed using the built-in algorithms in Harmony. Nuclei were initially identified using the Hoechst 33342 channel, followed by cell segmentation using the combined ChromaLive Red (CL488), ChromaLive Yellow (CL561) and AnnexinV-Alexa647 signals. This workflow generated nuclear, cytoplasmic and whole-cell segmentation masks. Morphological features as well as fluorescence intensity and texture measurements, were extracted for each of the four fluorescence channels across the three segmented compartments. Measurements were exported at the individual cell-object level for subsequent analysis.

### Cell death classification and drug-response analysis

Data processing and statistical analyses were performed in R (Version 4.4.2) using Positron IDE and quarto notebooks. Object-level image-analysis measurements were compiled from the individual data summaries exported from Harmony into a unified dataset.

A gradient boosting machine (GBM) classifier was developed using the H2O framework (v3.46.0.11) in R^45^ to classify individual cell objects as alive or dead. Reference classes were defined using untreated controls (Alive) and cells treated with combined 1000 nM Navitoclax and 1000 nM S63845 (Dead). Image-derived fluorescence intensity, morphological, and texture features were used as model predictors. Hyperparameters were optimised through sequential initial and refined random-discrete grid searches using three-fold cross-validation, with folds grouped by tissue sample. Candidate models were evaluated using out-of-fold predictions and tissue-sample-level area under the receiver operating characteristic curve (AUC). The selected model used a Bernoulli distribution with the following hyperparameters: *ntrees* = 218, *learn_rate* = 0.04, *max_depth* = 10, *sample_rate* = 0.85, and *col_sample_rate* = 0.2. This configuration was subsequently evaluated using five-fold cross-validation, with folds assigned at the tissue-sample level. The final model was applied to the complete object-level dataset to generate predicted probabilities and classifications of cell death.

For downstream drug-response analysis, wells containing fewer than 10 cell objects were excluded. Tissue samples in which more than 50% of cells were classified as dead in DMSO control wells were labelled as unsuccessful and also excluded. The proportion of dead cells was calculated for each well using the GBM-derived classifications. Well-level percentages were then averaged across replicate wells within each treatment condition to obtain treatment-level cell-death measurements. Synergy between drug combinations was evaluated using a Zero Interaction Potency (ZIP) model^46^ via the *synergyfinder* package (v3.20.0) in R^47^.

### Data and code availability

Tabulated data underlying the figures are provided in Supplementary Materials. RNA-seq data and code used for analysis are deposited in Dataverse (https://doi.org/10.5683/SP4/4SOWII and https://doi.org/10.5683/SP4/UKMMWZ).

## Results

### Establishment of GEP-NET patient-derived organoids (PDOs) in hydrogel cups for high-throughput analysis

Establishment of PDOs from low-grade, well-differentiated NETs has been challenging. Although previous studies have successfully maintained PDOs for up to 4 passages, these efforts did not yield meaningful expansion for high-throughput drug screening, especially for low-grade G1/2 NETs^31–33^. Similarly, our own observations show that cancer cells from low-grade, well-differentiated NETs spontaneously formed organoids when dissociated and plated in low-adherent culture conditions, but could not be expanded over repeated passages (**Figure S1A**). Thus, we explored the feasibility of generating PDOs from freshly dissociated tumour samples in a high-throughput format and using them to perform drug treatments. Surplus surgical tissues from patients diagnosed with GEP-NET were obtained immediately after surgery, subjected to mechanical and enzymatic digestion, and the resulting cells were seeded in 384-well plates in serum-free, Matrigel-free, chemically defined media (**Figure 1A**). To monitor drug response by high-content confocal microscopy, flat-bottom plates are required, but we were unable to successfully generate PDOs using this approach. To promote spheroid formation while maintaining imaging compatibility, cells were seeded into hydrogel coated wells which form a U-shape in each well, leading to successful PDO establishment (**Figure 1B**). We subsequently tested different initial cell seeding densities (500, 1,000, or 2,000 cells per well) and found that PDO formation was successful in the range of cell densities tested. Although PDOs were generally larger with more cells seeded, the differences were not significant, particularly between 1,000 and 2,000 cells per well (**Figures S1B and S1C**). As such, a concentration of 1,000 cells per well was used for the remainder of the study. To monitor PDO growth, we performed brightfield imaging weekly which showed cells clustering at the centre of the well immediately after plating (**Figure 1C**). PDOs began to form after 1 week in culture and could be maintained with weekly media refreshments for up to 6 weeks without passaging, which was the longest period examined in this study. Once formed, the PDOs maintained a relatively constant size and morphology throughout the culture period, as would be expected for G1/2 GEP-NETs with a low proliferation rate.

**Figure 1.**
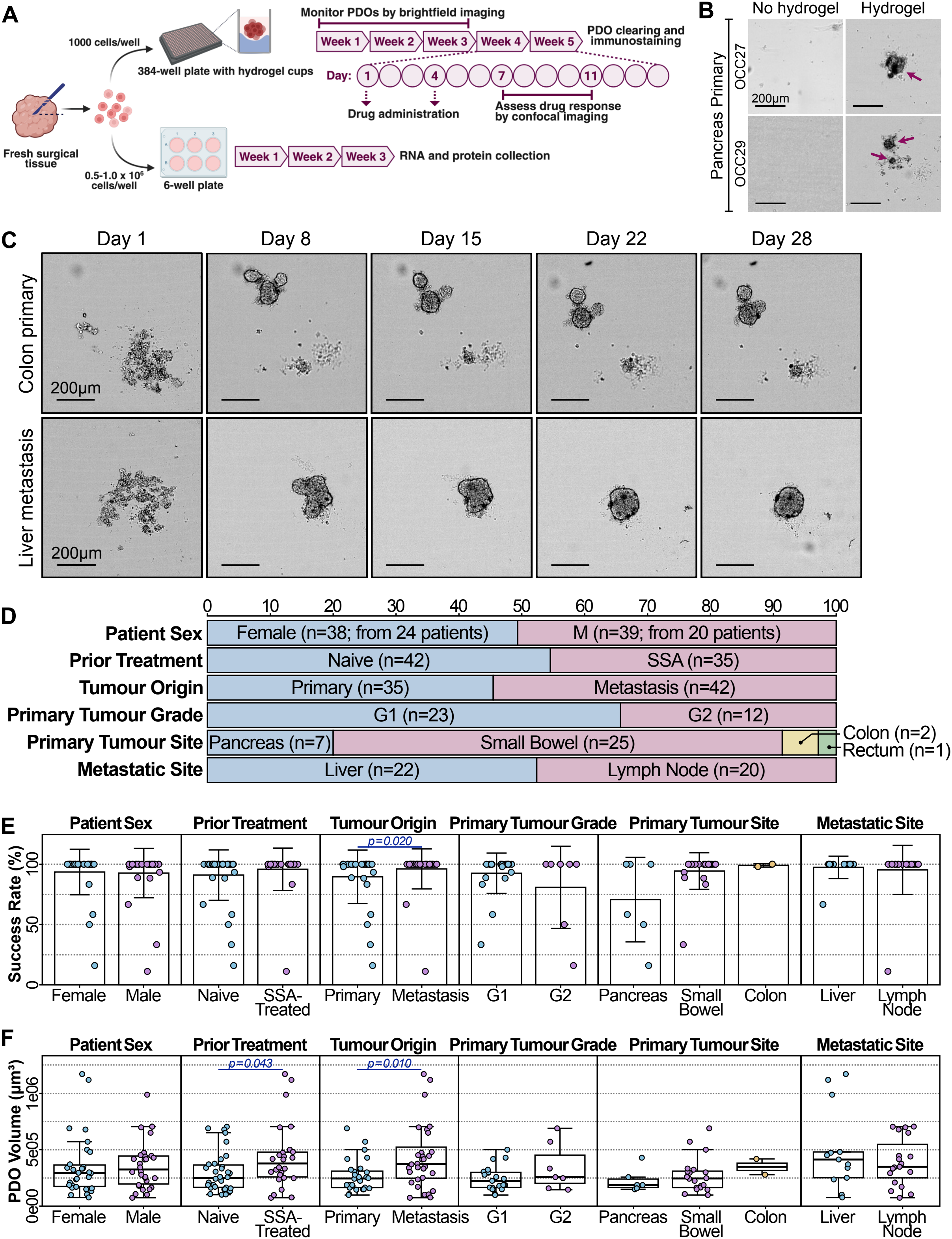
Establishment of a patient-derived tumour organoids for low-grade, well-differentiated GEP-NETs. (A) Schematic of PDO establishment in a 384-well plate and 6-well plate format. (Created with BioRender.com.) (B) Representative brightfield images of PDO formation in the absence or presence of hydrogel cups in 384-well plates. (C) Representative brightfield confocal images of PDOs in 384-well plates, taken weekly for 4 weeks total. (D) Summary of patient clinical characteristics and pathological characteristics of tumours used to establish PDOs. (E) Bar plot showing the rate of successful PDO formation across samples with different clinicopathological characteristics. Successful PDOs are defined as having a total volume (sum of individual cell volumes) of greater than 30 μm^3^. Data is presented as mean ± SD. Each point represents one sample. Statistical comparison was performed using Wilcoxon rank-sum test. (F) Box plot showing PDO volume across samples with different clinicopathological characteristics. Each point represents one sample. Statistical comparison was performed using Wilcoxon rank-sum test.

Between March 2024 and August 2026, 77 samples from 44 GEP-NET patients were used for high-throughput PDO generation. These include 35 primary tumours from small bowel (SB), pancreas, colon, or rectum, and 42 metastases from lymph node (LN) or liver (**Figure 1D; Supplementary Table 1**). Of note, all patients in this cohort had low-grade disease (G1/2), and approximately half of the patients received systemic treatment with somatostatin analogues (SSA) before surgery. We observed that the total number of viable cells we could derive from each specimen increased with the specimen’s weight, while the ratio of live to dead cells remained relatively consistent across samples (**Figure S1D**). We were able to establish PDOs at an average success rate of around 80%, which was not influenced by tumour site, grade, patient sex, or treatment history (**Figure 1E**). Notably, we could not derive any PDOs from one primary SB tumour and one LN metastasis, both originating from patient OCC74; further pathological examination confirmed that the disease was in fact adenocarcinoma in nature and not neuroendocrine as initially diagnosed. Using a seeding density of 1,000 viable cells per PDO, we estimated that approximately eight PDOs could be established per milligram of GEP-NET tissue (**Figure S1E**), corresponding to approximately 4,000 PDOs from an average neuroendocrine tumour tissue sample weighing 0.5 g. For the purposes of this study, the maximum number of PDOs derived from an individual tumour specimen was 953. Finally, PDOs derived from NETs treated with SSA and metastatic tumours generally formed larger organoids after three weeks in culture than those from treatment-naïve and primary tumours, respectively. We observed no significant difference in PDO volume between tumours of different tissue origins or grades, or between male and female patients (**Figure 1F**). Overall, we have developed a method for efficient generation of short-term, zero-passaged, PDOs from low-grade, well-differentiated GEP-NETs that maximally utilises patient tissue and facilitates high-throughput drug screening.

### GEP-NET PDOs recapitulate low proliferation rates and expression of neuroendocrine markers in culture

To examine the fidelity of the PDOs under the culture conditions used, we seeded cells in low-adherent 6-well plates (**Figure 1A**) to facilitate isolation of sufficient material, and performed longitudinal bulk RNA sequencing at time points corresponding to PDO formation and treatment administration (weeks 1 and 3 post-seeding, respectively). Principal component analysis demonstrated limited separation differences between 1- and 3-week-old PDOs (**Figure 2A**), suggesting that PDOs maintain a stable transcriptomic profile under the present culture conditions. Accordingly, we found minimal changes in gene expression in cultured PDOs over time, with fewer than 5% of genes showing significant up- or down-regulation (**Figure 2B; Supplementary Tables 2 and 3**). Using the EPIC algorithm^40^, we estimated an average 83% tumour purity in 3-week-old PDOs and modest changes from matched 1-week-old samples in most cases (**Figure 2C**), indicating that PDOs consist primarily of tumour cells with minimal microenvironmental infiltration at the time of treatment. In line with this, expression of neuroendocrine markers was maintained in 3-week-old PDOs, and no significant change in *MKI67* was observed during culture (**Figure 2D**). Between matched longitudinal samples, gene set enrichment analysis revealed a decrease in immune and endothelial functions in week 3 PDOs compared to week 1 (**Figure S2A**), consistent with a decreased expression of T cell, dendritic cell, and mast cell markers (**Figure S2B**). Whether these transcriptomic changes reflect the loss of microenvironmental cell populations during culture or changes in their gene expression profiles remains to be determined.

**Figure 2.**
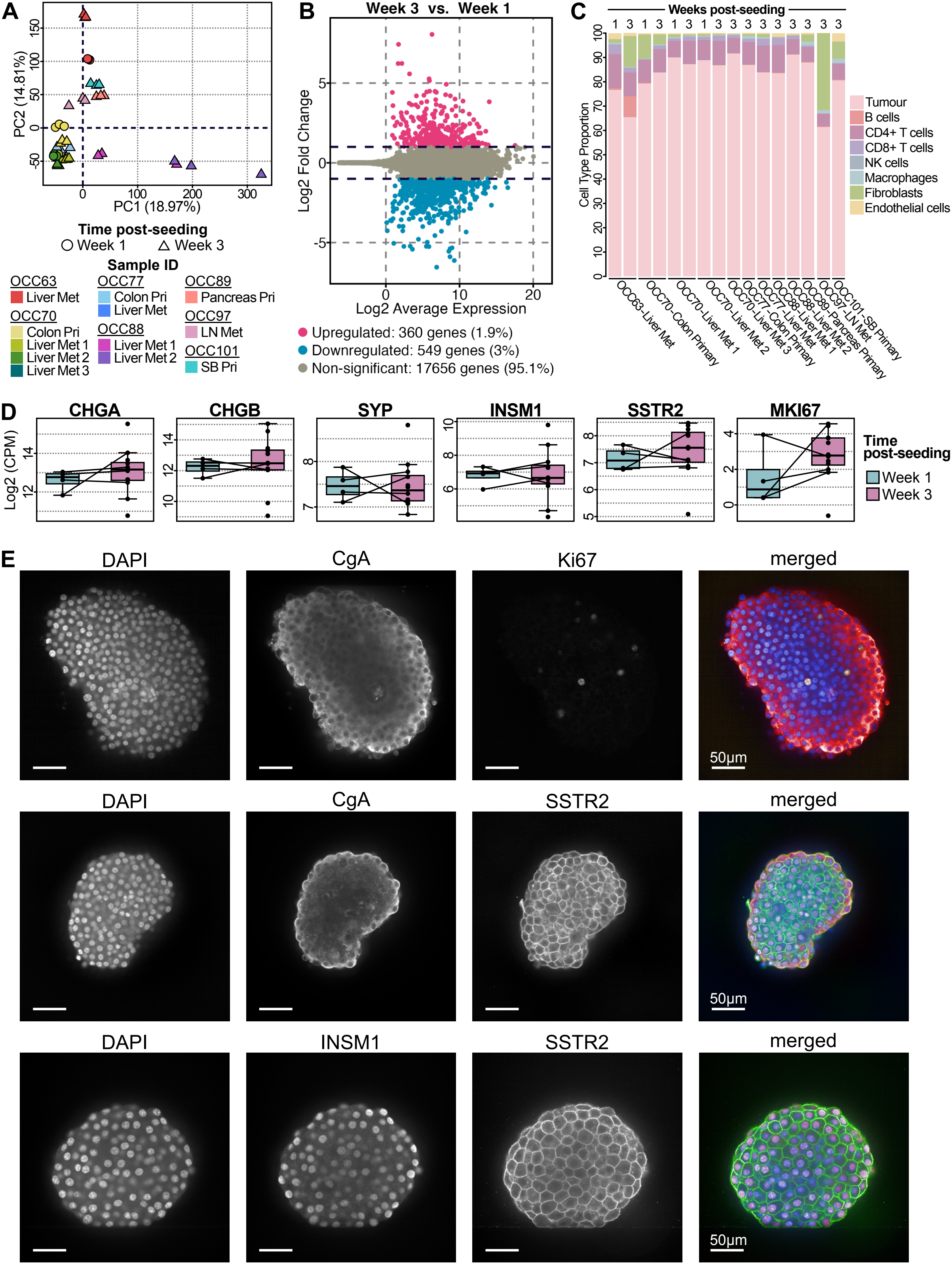
GEP-NET PDOs retain neuroendocrine phenotype and are stable in culture. (A) PCA plot of PDOs’ gene expression 1 or 3 weeks after establishment. Percentage of overall variance explained by each principal component is labelled on the respective axis. (B) MA plot of gene expression changes between week 1 and week 3 PDOs. Each point represents one gene. Genes with ≥ 2-fold change in expression are highlighted. (C) Bar plot showing proportion of tumour and microenvironmental cell types constituting PDOs 1 or 3 weeks after establishment, derived using the EPIC algorithm. (D) Box plot of neuroendocrine gene expression in PDOs 1 or 3 weeks after establishment. Each point represents one sample, averaged across 3 technical replicates. Matched samples are connected by straight lines. Statistical comparison was performed using Wilcoxon signed-rank test. (E) Representative multiplex immunofluorescence confocal images of 3-week-old PDOs stained for chromogranin A, Ki-67, SSTR2, and INSM1, along with DAPI for DNA content after clearing. Images were collected as z-stacks at 2 µm intervals, and the maximum projection across all planes is shown. Scale bar, 50 μm. See Supplementary Videos 1–3.

To corroborate the transcriptomic findings at the protein level, particularly the expression of neuroendocrine markers in PDOs at the time of treatment, we performed multiplex immunofluorescence staining of 3- to 5-week-old PDOs for CgA, INSM1, SSTR2, and Ki-67. Notably, the PDOs were subjected to a previously described protocol for tissue clearing prior to immunostaining^42^, facilitating optimal clarity while preserving their 3-dimensional structure (**Figure S2C**). High-content confocal imaging of stained PDOs confirmed the prevalence and expected subcellular localisation of neuroendocrine markers (nuclear INSM1, cytoplasmic CgA, and cell membrane SSTR2), as well as a small proportion of proliferating tumour cells indicated by positive staining for both Ki-67 and CgA, in line with a low-grade, well-differentiated clinical classification of the original patient tumours (**Figures 2E and S2D–F; Supplementary Videos 1–3**).

### Anti-apoptotic proteins are selectively expressed in GEP-NET cells

Apoptosis is crucially implicated in the progression and therapeutic response of NETs^18,19^. In parallel, pharmacological activation of intrinsic apoptotic signalling by BH3-mimetics has yielded therapeutic benefits in pre-clinical models of aggressive, high-grade NETs^21^. To begin dissecting the therapeutic potential of BH3-mimetics in low-grade, well-differentiated GEP-NETs, we first interrogated the expression of genes coding for key anti-apoptotic regulators and apoptosis effectors (**Figure 3A**) using single-cell RNA sequencing data from pancreatic and small bowel NET patients, generated by our group or from previous independent studies^48,49^. We found that GEP-NET cancer cells expressed genes encoding the anti-apoptotic proteins BCL-xL, BCL-w, and MCL-1, whereas the expression of *BCL2* (encoding BCL-2) was low in tumour cells and higher in several immune cell types (e.g., B cells and T cells) in the tumour microenvironment (**Figures S3A–C**). Between the two effectors, *BAX* showed slightly more prominent expression than *BAK1*. Within tumour cells, no significant difference in apoptotic gene expression was observed across patient sex, tumour origin, or tumour grade (**Figure 3B**).

**Figure 3.**
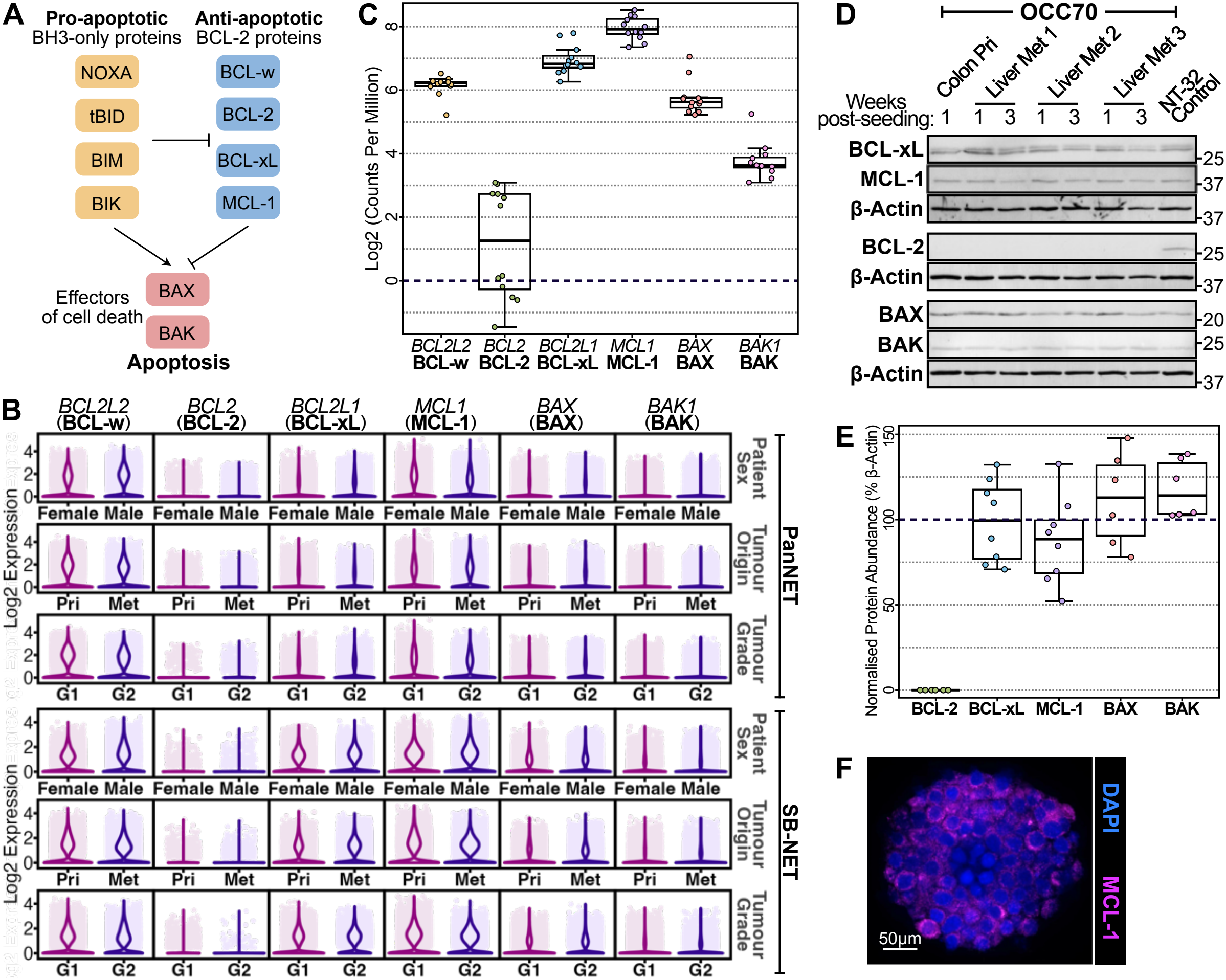
GEP-NETs express anti-apoptotic BCL-2 proteins and apoptosis effectors. (A) Schematic of key apoptosis regulators. (B) Violin plot of apoptotic gene expression in tumour cells from PanNET and SB-NET patients, stratified by clinical characteristics. scRNA-seq data was generated by our lab. (C) Box plot of apoptotic gene expression in PDOs 3 weeks after establishment. Each point represents one sample, averaged across 3 technical replicates. (D) Representative Western blot images of apoptotic proteins in PDOs 1 or 3 weeks after establishment. NT-32 PanNEC cell line was used as a positive control. (E) Box plot of normalised protein abundance in 3-week-old PDOs (n = 8). Protein levels were normalised to β-Actin. (F) Representative confocal immunofluorescence image of a 3-week-old PDO stained for MCL-1 and DAPI. Images were collected as z-stacks at 2 µm intervals, with one section from the middle of the z-stack shown. Scale bar, 50 μm. See Supplementary Video 4.

Next, we verified the expression of apoptotic genes in our GEP-NET PDOs by bulk RNA sequencing. We found that 3-week-old PDOs expressed all anti-apoptotic genes except *BCL2*, as well as lower levels of *BAK1* than *BAX* (**Figure 3C**), recapitulating the expression profile in GEP-NET patients. Their expression levels were also largely unaltered by the present culture conditions, with less than 2-fold change throughout the culture period (**Figure S3D**). Using western blotting, we also showed that BCL-xL, MCL-1, BAX, and BAK proteins were present and demonstrated no significant difference in abundance across time in culture (**Figures 3D–E and S3E–F**). BCL-2 protein was undetectable in PDOs at either time point, in either primary or metastatic samples. Finally, immunostaining of cleared PDOs also showed pervasive MCL-1 expression in most cells (**Figure 3F; Supplementary Video 4**).

Altogether, these suggest that our PDOs maintain the same expression pattern of key apoptosis regulators as GEP-NET patients, making them suitable models for investigating the apoptotic machinery of GEP-NETs.

### Low-grade, well-differentiated GEP-NETs have an intact apoptotic machinery

Obtaining and accurately quantifying phenotypic readouts, such as apoptosis, from high-throughput drug screens necessitates high-content imaging approaches that provide detailed, single cell-level information. Furthermore, 3D spheroidal structures are often prone to disintegration or detachment during the fixation and repeated washing steps of traditional fluorescence-based imaging techniques. To address these challenges, we recently developed a fluorogenic, non-toxic dye called ChromaLive^43^, which does not bind to nucleic acids or any specific protein but instead integrates passively into lipid membranes. ChromaLive exhibits two spectroscopic patterns: CL561 corresponds to mitochondrial localisation and highlights metabolic activity, whilst CL488 corresponds to accumulation in other cytoplasmic membranes and some extracellular secretions; machine learning algorithms enable evaluation of cell stress from images of CL488^43^. These features render ChromaLive biologically inert and suitable for studying transient, dynamic changes in cell state. Indeed, recent studies have effectively applied ChromaLive and high-content confocal microscopy to characterise apoptosis and drug response in monolayer cell culture systems^43,50^. Here, we used ChromaLive in combination with the nucleic acid-binding dye Hoechst and fluorescently labelled Annexin V, a marker that binds to phosphatidylserine exposed at the cell surface during apoptosis, for 3D imaging of our PDOs to generate quantifiable readouts of cell death.

First, to determine whether the apoptosis pathway is active in GEP-NETs, we inhibited all anti-apoptotic proteins using a combination of two BH3-mimetic compounds with well-characterised specificity: Navitoclax (ABT-263; targets BCL-2, BCL-xL, and BCL-w) and S63845 (targets MCL-1) (**Figures 4A and 4B**). Using the imaging approach described above, we demonstrated the induction of apoptosis in our PDOs in response to treatment. Specifically, vehicle-treated PDOs displayed intact nuclei, weak Annexin V staining, and bright CL561 signal—characteristic of healthy, metabolically active cells. In contrast, PDOs treated with the BH3-mimetic combination demonstrated nuclear condensation (blue), high Annexin V positivity (green), attenuated CL561 (yellow), as well as increased intensity and altered subcellular localisation of CL488 signals, suggesting elevated stress and activation of apoptosis in these PDOs (**Figures 4C and S4A**). To obtain a quantitative readout of treatment response, particularly cell death, we implemented a Gradient Boosting Machine (GBM) model which labels each cell within a single PDO as either live or dead, allowing us to determine the proportion of dead cells within the PDO. Using this approach, we showed that the combination of Navitoclax and S63845 induced apoptosis in a dose-dependent manner, whereas either compound alone was ineffective (**Figures 4C and 4D**). In line with this, computational evaluation of potential drug interactions predicted a strong synergistic effect between Navitoclax and S63845 (**Figure 4E; Supplementary Table 4**). Although we observed a heterogeneous response to Navitoclax alone, only 4 of 26 samples showed more than 75% cell death at the highest dose (**Figure 4F**). In contrast, we observed responses with over 75% cell death in all but 3 samples with the combination treatment, regardless of the tumours’ clinical features, including prior treatment and disease site (**Figures 4F, 4G, and S4B**). The failure of Navitoclax monotherapy to elicit apoptosis in the majority of samples suggests a crucial role for MCL-1 inhibition. On the other hand, MCL-1 inhibition alone is insufficient for apoptosis, as indicated by the ineffectiveness of S63845 single treatment in all PDOs. Within individual patients, we observed largely consistent responses between multifocal primary tumours or synchronous metastases. The most notable exception was OCC60 liver metastasis and OCC70 liver metastasis 1, which responded to Navitoclax monotherapy in contrast to other tumour samples from the same patients (**Figure S4C**).

**Figure 4.**
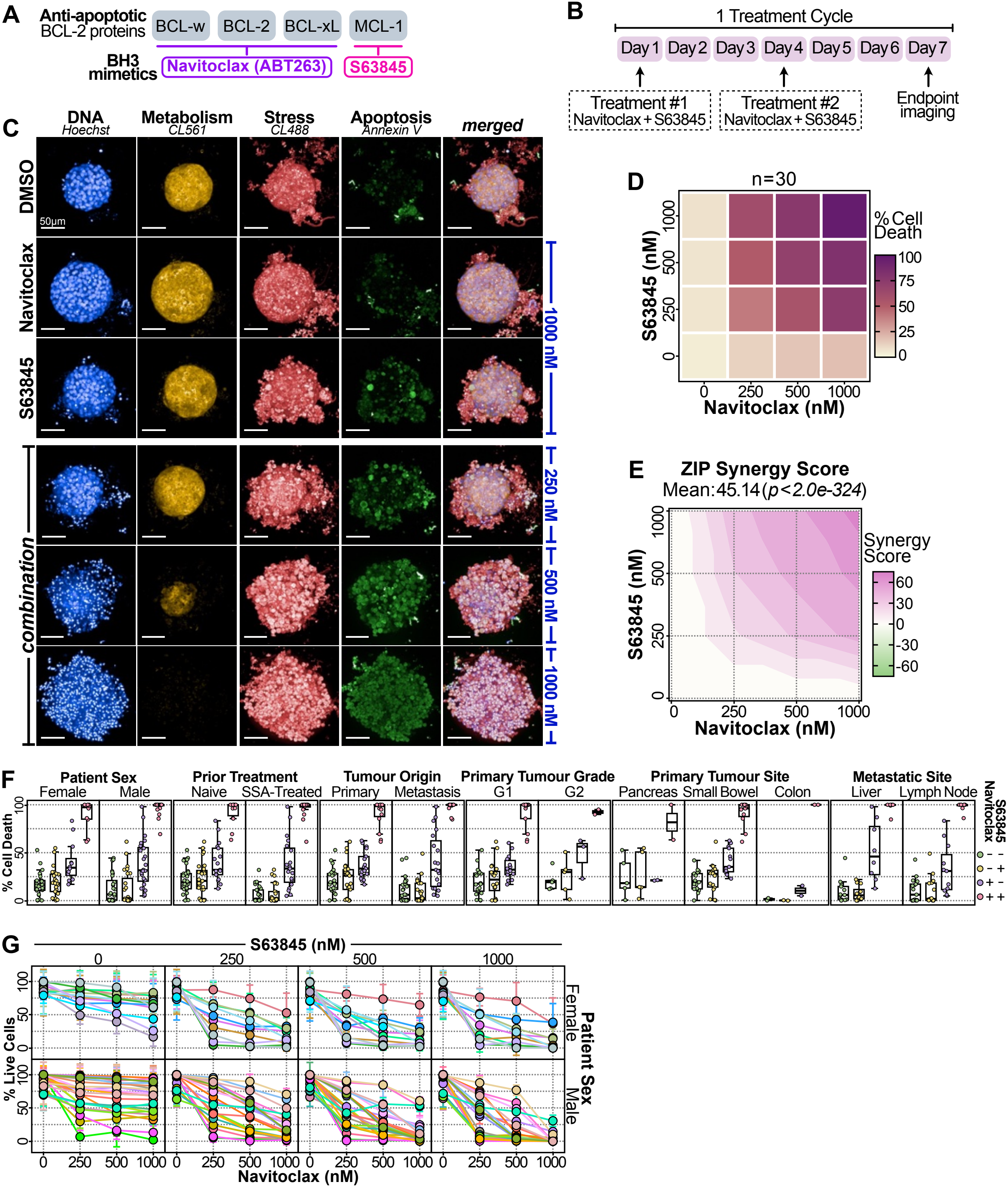
GEP-NET PDOs are sensitive to BH3-mimetics. (A) Schematic of BH3-mimetics used and their respective targets. (B) Schematic of treatment timeline. (C) Representative endpoint confocal images of PDOs treated with vehicle, BH3-mimetic monotherapies, or a combination at varying doses. PDOs were stained with Hoechst for DNA content, ChromaLive dye for metabolic activity and stress, and fluorescently labelled Annexin V for apoptosis. Images were collected as z-stacks at 2 µm intervals, and the maximum projection across all planes is shown. Scale bar, 50 μm. (D) Heatmap of cell death per PDO at endpoint following treatment with varying doses of Navitoclax and S63845, averaged across all samples tested (n = 30). (E) Interpolated contour plot of Zero Interaction Potency (ZIP) synergy score between Navitoclax and S63845 across all samples tested. (F) Box plot of percentage cell death per PDO at endpoint following treatment with vehicle, single agents, or both at 1000 nM, stratified by patient and tumour clinicopathological characteristics. Each point represents one sample, averaged across 3 or 4 technical replicates. (G) Response curves of individual PDOs at endpoint following treatment with varying doses of Navitoclax and S63845, stratified by patient sex. Data is presented as mean ± SD across 3 or 4 technical replicates per sample at each dose combination.

Collectively, our data support the presence of an intact and targetable apoptotic machinery in low-grade, well-differentiated GEP-NETs, which is independent of tumour grade, tissue of origin, patient sex, and prior therapeutic interventions. Furthermore, our results implicate MCL-1 activity to be important for GEP-NET survival.

### Co-inhibition of BCL-xL and MCL-1 is insufficient to elicit apoptosis in GEP-NETs

Having determined that concurrent inhibition of all anti-apoptotic BCL-2 proteins effectively triggers GEP-NET apoptosis, we then examined whether GEP-NETs depend on particular BCL-2 protein(s) for survival. To this end, we subjected the PDOs to BH3-mimetic drugs with demonstrated specificity against single BCL-2 proteins: Venetoclax, targeting BCL-2, and A1331852, targeting BCL-xL. Consistent with a deficiency of *BCL2* transcript and protein, Venetoclax had no effect on the survival of PDOs and did not exhibit synergy with the MCL-

1 inhibitor S63845 in all samples tested (**Figures S5A–S5B and S5E**). Similarly, inhibition of BCL-xL alone with A1331852 failed to induce robust apoptosis in most samples, whereas the combination of A1331852 and S63845 elicited some degree of apoptosis in a subset of PDOs (**Figures S5C–S5E**). Nevertheless, no strong synergy was noted, and the effect was less pronounced than the combination of Navitoclax with S63845. We did not examine the effect of BCL-w alone as no BCL-w-specific inhibitors had been reported at the time of this study. Overall, our data suggest that concurrent inhibition of BCL-w, BCL-xL, and MCL-1—either directly or indirectly—is necessary to elicit apoptosis in low-grade, well-differentiated GEP-NETs.

### Pelcitoclax effectively induces GEP-NET apoptosis upon MCL-1 inhibition

Although highly effective, Navitoclax and S63845 have limited clinical translation due to their associated toxicities: Navitoclax has been linked to thrombocytopenia arising from BCL-xL inhibition in mature platelets^51^, and MCL-1 inhibition may predispose patients to cardiotoxicity^52^. As such, we investigated alternative strategies to activate the apoptotic machinery in GEP-NETs, first by examining whether we could substitute Navitoclax with the second-generation BH3-mimetic, Pelcitoclax (APG-1252). Pelcitoclax is a prodrug that exhibits limited cellular permeability in circulation and requires conversion to its active form (APG-1252-M1) in tumour cells. Indeed, a recent Phase I study has demonstrated its safety in patients with advanced solid tumours of various origins^21^. While Pelcitoclax is generally considered a dual BCL-2/BCL-xL inhibitor, its effect on BCL-w has not heretofore been investigated.

To evaluate the feasibility of using the prodrug Pelcitoclax in place of Navitoclax, we first compared the apoptosis-inducing capacity of its active metabolite, APG-1252-M1, to that of Navitoclax in our GEP-NET PDOs (**Figure 5A**). Similarly to Navitoclax, APG-1252-M1 alone elicited a heterogeneous response with around one-fourth of the samples showing more than 75% cell death at the highest dose tested (**Figures 5B and 5E**). However, APG-1252-M1 synergised strongly with the MCL-1 inhibitor S63845 to trigger apoptosis in a dose-dependent manner, exhibiting a mean synergy score comparable to that of Navitoclax with S63845 (**Figures 4D and 5D**). Furthermore, response to the combination treatment was observed in all 24 samples tested, with no significant variability across clinically diverse tumours (**Figures 5E, 5F, and S6A**). Within individual samples, response kinetics to APG-1252-M1 and Navitoclax were also highly congruent at all doses in all 24 samples (**Figure S6B**), indicating that Pelcitoclax can be an effective substitute for Navitoclax.

**Figure 5.**
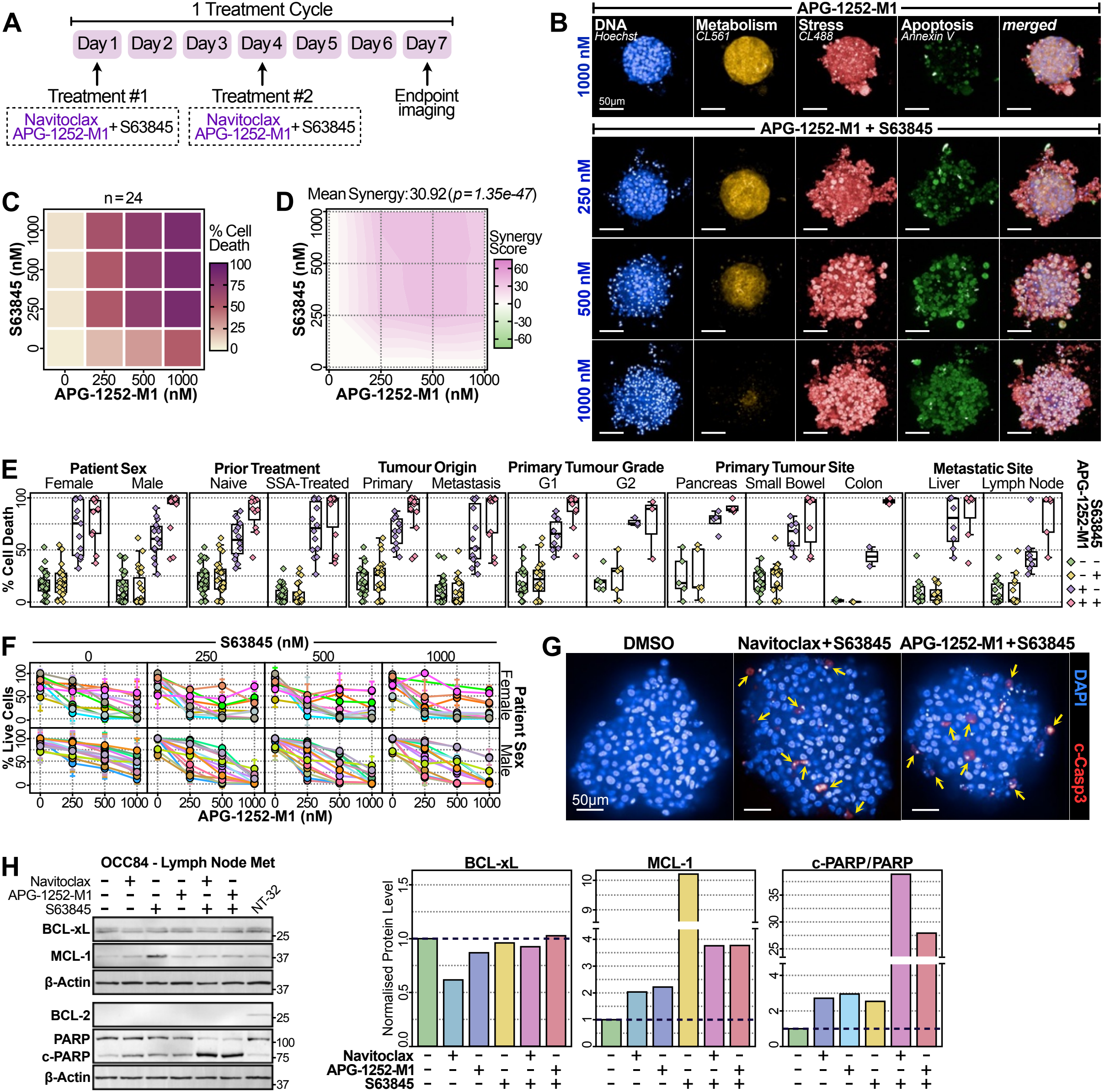
The active metabolite of Pelcitoclax, APG-1252-M1, triggers apoptosis of GEP-NET PDOs in combination with MCL-1 inhibition. (A) Schematic of treatment timeline. (B) Representative endpoint confocal images of PDOs treated with APG-1252-M1 alone or in combination with S63845 at varying doses. PDOs were stained with Hoechst for DNA content, ChromaLive dye for metabolic activity and stress, and fluorescently labelled Annexin V for apoptosis. Images were collected as z-stacks at 2 µm intervals, and the maximum projection across all planes is shown. Scale bar, 50 μm. (C) Heatmap of cell death per PDO at endpoint following treatment with varying doses of APG-1252-M1 and S63845, averaged across all samples tested (n = 24). (D) Interpolated contour plot of Zero Interaction Potency (ZIP) synergy score between APG-1252-M1 and S63845 across all samples tested. (E) Box plot of percentage cell death per PDO at endpoint following treatment with vehicle, single agents, or both at 1000 nM, stratified by patient and tumour clinicopathological characteristics. Each point represents one sample, averaged across 3 or 4 technical replicates. (F) Response curves of individual PDOs at endpoint following treatment with varying doses of APG-1252-M1 and S63845, stratified by patient sex. Data is presented as mean ± SD across 3 or 4 technical replicates per sample at each dose combination. (G) Representative confocal immunofluorescence images of PDOs treated with vehicle or a combination of BH3-mimetics at 500 nM for 24 hours. PDOs were fixed, cleared, and stained for cleaved Caspase-3. Images were collected as z-stacks at 2 µm intervals, and one representative plane is shown for each condition. Scale bar, 50 μm. Positively staining cells are highlighted. See Supplementary Videos 5–7. (H) Representative Western blot and quantification of BCL-2 protein levels and ratio of cleaved to full-length PARP in PDOs treated with vehicle, single BH3-mimetics, or combinations at 500 nM for 24 hours. NT-32 cell line was used as control. Normalised protein levels to β-Actin were compared to those in vehicle-treated PDOs.

We then sought to characterise the pro-apoptotic mechanisms of BH3-mimetics in GEP-NETs. To this end, PDOs treated with the combination of APG-1252-M1/Navitoclax and S63845 (at a dose of 500 nM per agent) were subjected to immunofluorescence staining and Western blotting after 24 hours, when cell death was first observed with the combination treatment. Immunofluorescent staining of cleared PDOs revealed more cells positive for cleaved Caspase-3 and cleaved PARP after treatment with APG-1252-M1/Navitoclax and S63845 than in vehicle-treated PDOs (**Figures 5G and S6C; Supplementary Videos 5–10**). Using Western blotting, we observed a shift from full-length to cleaved PARP in combination treatments compared with vehicle-treated PDOs (**Figures 5H and S6C**). Cleavage and activation of Caspase-3 represent a late step in the apoptotic signalling cascade, and subsequent cleavage of PARP by Caspase-3 marks the execution stage of intrinsic apoptosis wherein cells commit irreversibly to death^53^. The presence of these markers thus signifies the induction of apoptotic cell death by BH3-mimetics. Additionally, we found a marked increase in MCL-1 levels elicited by S63845 alone, and to a lesser extent by the co-treatment of S63845 and APG-1252-M1 or Navitoclax (**Figures 5H and S6D**). Binding of S63845 inhibits the activity of MCL-1 whilst incidentally stabilising the protein, otherwise degraded rapidly with a half-life of 20–40 minutes in most cell types^54,55^. The greater cellular stress induced by the co-treatment may have led to rapid protein turnover, thereby resulting in lower MCL-1 levels compared to the S63845 monotherapy. On the other hand, BCL-xL levels remained relatively stable across treatment conditions, consistent with previous *in vitro* observations^56^. BCL-2 was undetectable, consistent with a lack of *BCL2* gene expression (**Figure S3**). Taken together, our observations are in line with apoptotic cell death instigated by the combined, on-target effects of Navitoclax or APG-1252-M1 with S63845 in GEP-NET cells.

### Clinically approved systemic treatments for GEP-NETs synergise with Pelcitoclax

Given the considerable toxicity associated with MCL-1 inhibitors, we next sought to identify alternative means to sensitise GEP-NET cells to Pelcitoclax. Previous studies have shown that combination strategies of BH3-mimetics with chemotherapy or targeted therapy are effective in other cancer types (reviewed by Mukherjee *et al.*^57^). While chemotherapy is not used for low-grade GEP-NETs, we examined whether the combination of Pelcitoclax and the current standard-of-care (SOC) for low-grade GEP-NETs—including the tyrosine kinase inhibitors Cabozantinib and Sunitinib, mTOR pathway inhibitor Everolimus, and somatostatin analogue Octreotide—could effectively induce cell death in our PDOs. As above, we first combined these SOC agents with the active metabolite of Pelcitoclax, APG-1252-M1 (**Figure 6A**). We found that the tyrosine kinase inhibitors Cabozantinib and Sunitinib synergised with APG-1252-M1 in a dose-dependent manner, with over 75% cell death achieved at high doses of either compound (**Figures 6B–D and S7A**). The response kinetics were largely similar across all samples tested (**Figure S7B**). A moderate synergy was observed with Everolimus, but not with Octreotide (**Figures 6B–D and S7A**). Nevertheless, substantial nuclear condensation, loss of mitochondrial inner membrane potential, and increased stress in response to these combinations was observed for a subset of GEP-NET PDOs, suggesting that the drugs may be additive and/or that cell death was sufficiently delayed that it was under-scored at day 7 (**Figures S7A and S7B**). Notably, we observed little to no induced cell death when SOC treatments were tested as monotherapy after two rounds of treatment. Overall, our results indicate that APG-1252-M1, in combination with clinically approved treatments for low-grade NETs, can have a potent apoptosis-inducing synergistic effect.

**Figure 6.**
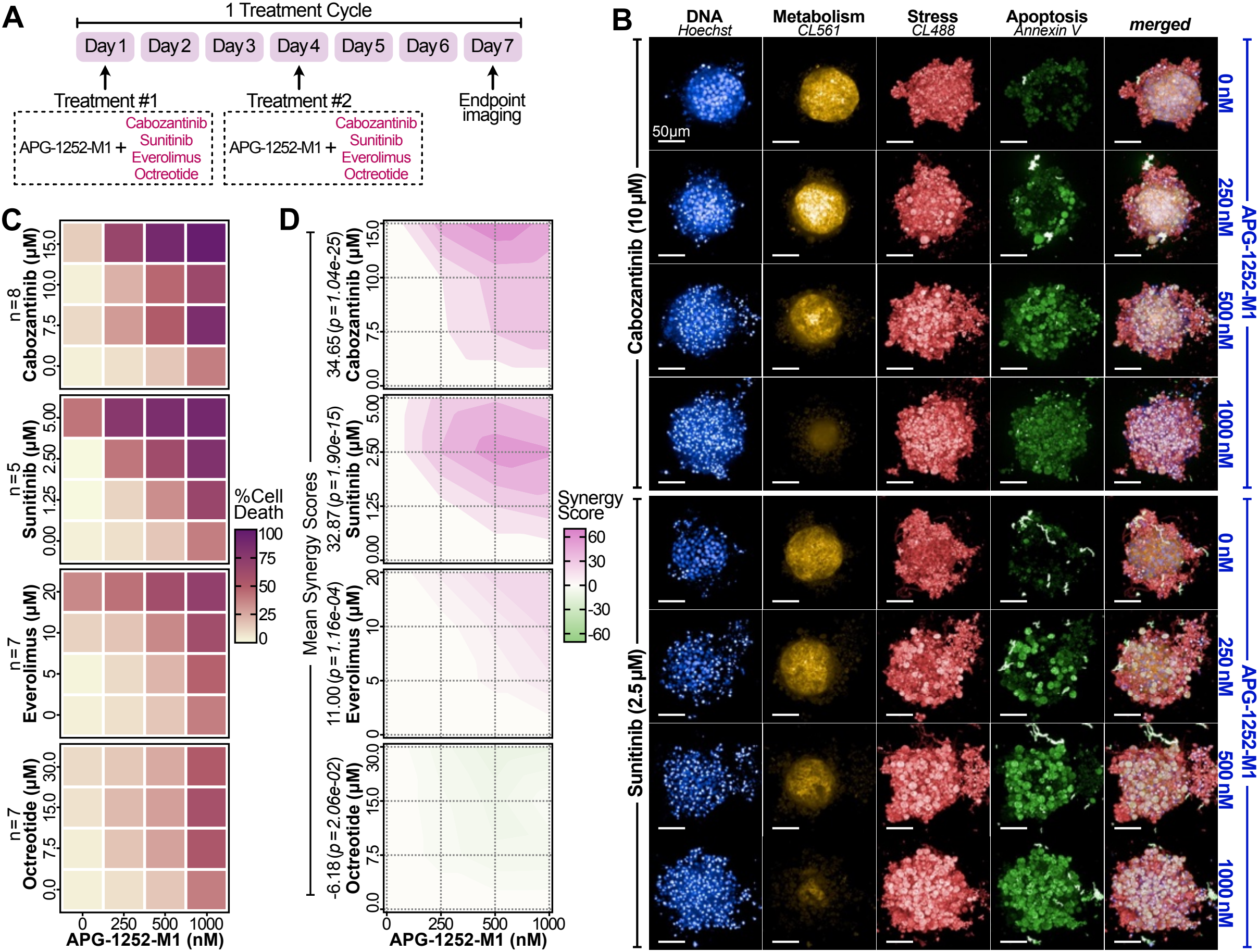
GEP-NET standard-of-care agents synergise with APG-1252-M1. (A) Schematic of treatment timeline. (B) Representative endpoint confocal images of PDOs treated with Cabozantinib or Sunitinib, alone or in combination APG-1252-M1 at varying doses. PDOs were stained with Hoechst for DNA content, ChromaLive dye for metabolic activity and stress, and fluorescently labelled Annexin V for apoptosis. Images were collected as z-stacks at 2 µm intervals, and the maximum projection across all planes is shown. Scale bar, 50 μm. (C) Heatmap of cell death per PDO at endpoint following treatment with varying doses of APG-1252-M1 and Cabozantinib, Sunitinib, Everolimus, or Octreotide, averaged across all samples tested for each condition. (D) Interpolated contour plot of Zero Interaction Potency (ZIP) synergy score between APG-1252-M1 and Cabozantinib, Sunitinib, Everolimus, or Octreotide, across all samples tested for each condition.

### The prodrug Pelcitoclax and Cabozantinib effectively trigger cell death in GEP-NET PDOs

Having shown that the active form of Pelcitoclax can effectively trigger apoptosis when combined with systemic SOC therapies, we then validated the efficacy of the prodrug Pelcitoclax, whose activity is contingent upon hydrolysis by esterases. In humans, carboxylesterases (CES), especially CES1 and CES2, are thought to be primarily responsible for drug metabolism^58^. These proteins mostly localise to the endoplasmic reticulum and are absent in platelets, thereby precluding Pelcitoclax activation in platelets and significantly lowering its toxicity^59^. Indeed, conversion of Pelcitoclax to the active metabolite has been shown in xenograft models to be 16-fold higher in tumours than in plasma^60^. Using our single-cell transcriptomic data from GEP-NET patients, we confirmed the expression of *CES1* and *CES2* genes in tumour cells, which is largely congruent across clinically divergent tumours (**Figures 7A and S8A–C**). Expression was also verified at the transcriptomic levels in the GEP-NET PDOs (**Figure 7B**).

**Figure 7.**
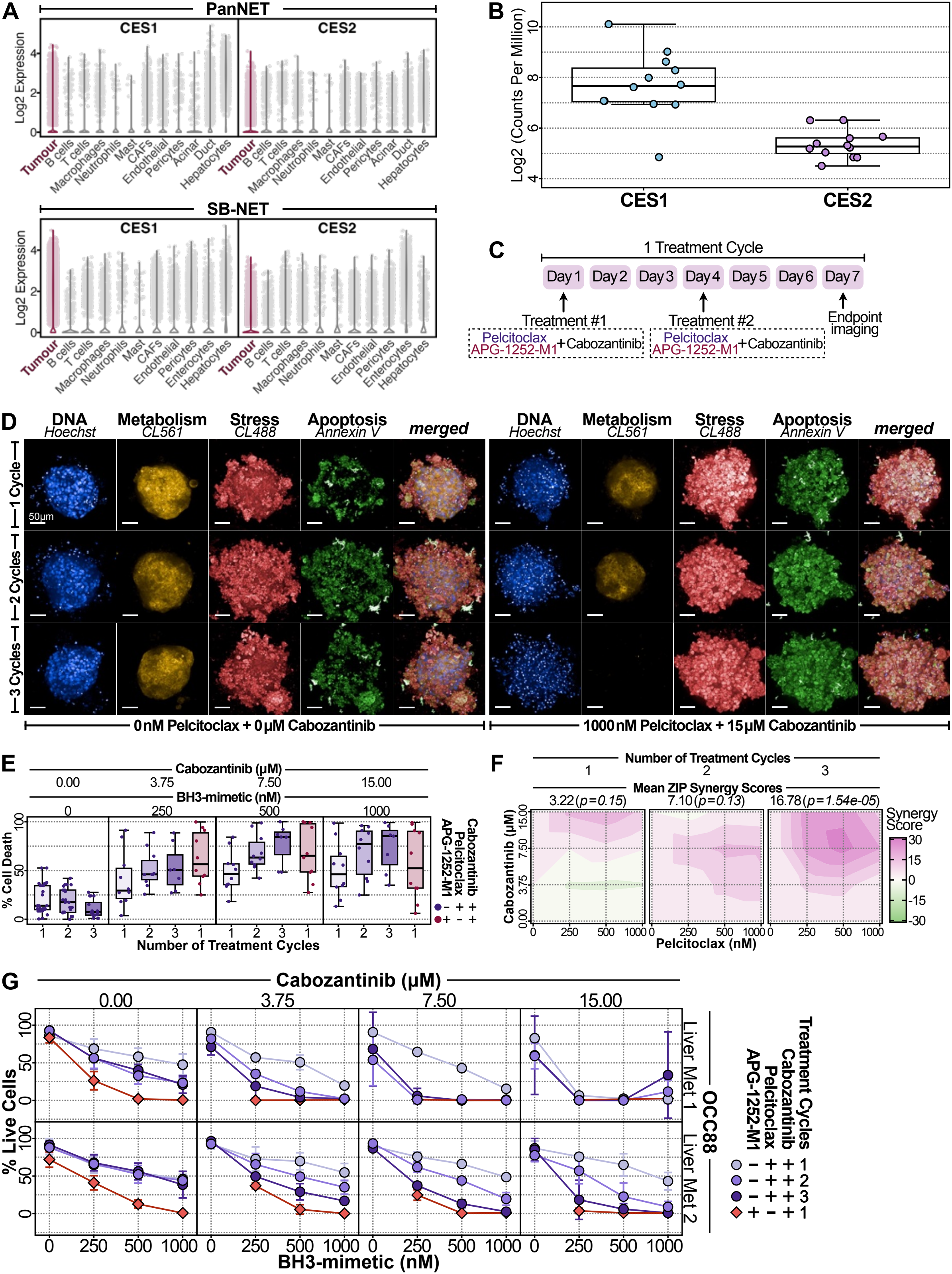
The prodrug Pelcitoclax induces apoptosis in combination with Cabozantinib. (A) Violin plots of *CES1* and *CES2* gene expression in PanNET and SB-NET patients, stratified by cell type. scRNA-seq data was generated by our lab. (B) Box plot of *CES1* and *CES2* gene expression in GEP-NET PDOs 3 weeks after establishment. Each point represents one sample, averaged across 3 technical replicates. (C) Schematic of treatment timeline. (D) Representative endpoint confocal images of PDOs treated with vehicle or a combination of Pelcitoclax and Cabozantinib for 1, 2, or 3 cycles. PDOs were stained with Hoechst for DNA content, ChromaLive dye for metabolic activity and stress, and fluorescently labelled Annexin V for apoptosis. Images were collected as z-stacks at 2 µm intervals, and the maximum projection across all planes is shown. Scale bar, 50 μm. (E) Box plot of percentage cell death per PDO at endpoint following treatment with varying doses of Pelcitoclax and Cabozantinib for 1, 2, or 3 cycles. Each point represents one sample, averaged across 3 or 4 technical replicates. (F) Interpolated contour plot of Zero Interaction Potency (ZIP) synergy score between Pelcitoclax and Cabozantinib for 1, 2, or 3 treatment cycles, averaged across all samples tested for each condition (n = 10). (G) Response curves of two representative samples following treatment with varying doses of Pelcitoclax and Cabozantinib for 1, 2, or 3 cycles. Data is presented as mean ± SD across 3 or 4 technical replicates at each dose combination.

To test the apoptosis-inducing efficacy of the prodrug, we first evaluated its synergy with the MCL-1 inhibitor, S63845, using one cycle of two treatments at day 1 and day 4, followed by imaging at day 7 (**Figure 7C**). Compared to its active metabolite, the combination of Pelcitoclax and S63845 was less efficient at inducing cell death and exhibited weaker synergy when we did one cycle of treatment (**Figure S8D**). We hypothesised that the active drug did not reach its effective concentration in the cells to induce apoptosis. To increase the efficacy of Pelcitoclax, we first tried increasing its dose. However, no significant improvement was observed even after increasing the prodrug dose to 2000 nM (**Figure S8E**), suggesting that conversion of the prodrug to its active form is likely the rate-limiting step. Therefore, we tested whether extending the treatment to two or three cycles would improve efficacy. We observed that increasing the number of cycles improved efficacy, achieving around 75% cell death after three cycles of treatment with Pelcitoclax with S63845 (**Figures S8F–H; Supplementary Table 5**).

Finally, we evaluated the combination of Pelcitoclax with Cabozantinib to induce apoptosis in GEP-NET PDOs, since the latter has demonstrated high response rates and efficacy in clinical trials for GEP-NETs of both pancreatic and extra-pancreatic origins^61^. Similarly to the Pelcitoclax/S63845 combination, a longer treatment regimen was required to efficiently induce apoptosis (**Figures 7D–G**). We found that the degree of cell death was positively correlated with both the dose and number of treatment cycles. Strikingly, at a dose of 7.5 μM Cabozantinib, 2 or 3 cycles of the Pelcitoclax/Cabozantinib co-treatment was at least as effective as the active metabolite, with over 75% cell death even at 250 nM of the prodrug. In sum, our results show that the prodrug Pelcitoclax robustly recapitulates the pro-apoptotic effect of its metabolite and synergises with Cabozantinib to induce apoptosis in GEP-NET PDOs.

### Cabozantinib lowers the apoptotic threshold of GEP-NETs

To investigate the basis of the synergistic interaction between Pelcitoclax and Cabozantinib, we examined the dose-dependent induction of apoptosis in GEP-NET PDOs. Whereas either agent alone induced minimal cell death, their combination resulted in a marked, dose-dependent increase in apoptosis, consistent with an enhanced sensitivity to Pelcitoclax-mediated cell death in the presence of Cabozantinib (**Figure 8A**).

**Figure 8.**
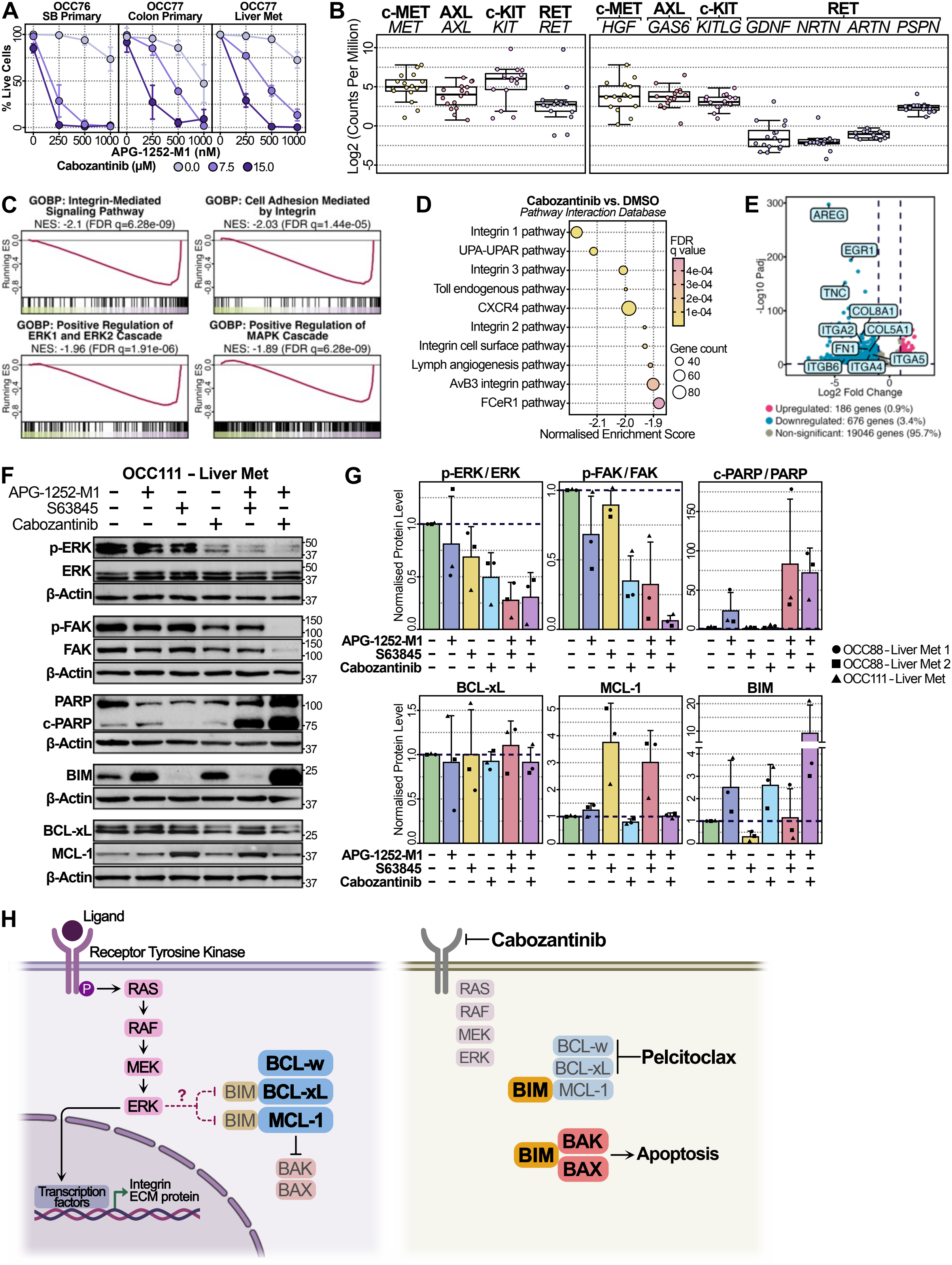
Cabozantinib lowers the apoptotic threshold of GEP-NET PDOs. (A) Response curves of three representative samples treated with varying doses of APG-1252-M1 and Cabozantinib. Data is presented as mean ± SD across 3 or 4 technical replicates at each dose combination. (B) Box plot of receptor tyrosine kinase (RTK) and their respective ligand gene expression in PDOs 3 weeks after establishment. Each point represents one sample, averaged across 3 technical replicates. (C) Representative GSEA plots of integrin- and MAPK-related gene sets significantly downregulated in Cabozantinib-treated PDOs. (D) Dot plot of top 10 gene sets downregulated in Cabozantinib-treated PDOs, by gene set enrichment analysis (GSEA) using the Pathway Interactions database. PDOs were treated with vehicle or 15 μM Cabozantinib for 24 hours. (E) Volcano plot of differential gene expression between Cabozantinib- and vehicle-treated PDOs. Genes with ≥ 2-fold change in either direction and FDR-adjusted p-value < 0.05 are considered differentially expressed. Genes involved in MAPK and integrin signalling are labelled. (F) Representative Western blot of full-length and cleaved PARP, phospho- and total FAK, phospho- and total ERK, BIM, BCL-xL, and MCL-1 in PDOs treated with vehicle, APG- 1252-M1 (500 nM), S63845 (500 nM), and/or Cabozantinib (15 μM) for 24 hours. (G) Quantification of BCL-xL, MCL-1, and BIM protein levels and ratio of cleaved to full-length PARP, p-ERK to total ERK, and p-FAK to total FAK in PDOs treated with vehicle, APG-1252-M1 (500 nM), S63845 (500 nM), and/or Cabozantinib (15 μM) for 24 hours. NT-32 PanNEC cell line was used as control. Normalised protein levels to β-Actin were compared to those in vehicle-treated PDOs. Values were averaged across 2 samples. (H) Model of the cooperative induction of apoptosis by Cabozantinib and Pelcitoclax in low-grade, well-differentiated GEP-NETs.

To begin dissecting the mechanisms through which Cabozantinib lowers the apoptotic threshold of GEP-NET cells, we first used our PDO transcriptomic data (**Supplementary Table 2**) to verify the expression of genes encoding receptor tyrosine kinases (RTKs) primarily targeted by Cabozantinib and their respective ligands. We found that the PDOs from low-grade NETs expressed high levels of *MET*, *AXL*, *KIT*, and low levels of *RET* (**Figure 8B**). A similar pattern was observed for their respective ligands (**Figure 8B**). As expected, the endothelial cell-specific receptors *VEGFR1-3* were not expressed in the NET PDOs, while their ligands, which act in a paracrine manner, were expressed at variable levels (**Figure S9A**). Next, we performed bulk RNA-seq after 24 hours of treatment (**Supplementary Table 6**), at which point we did not observe apoptosis with Cabozantinib monotherapy (**Figure S9B**). Compared to vehicle-treated PDOs, Cabozantinib-treated PDOs showed a downregulation of gene signatures associated with ERK and integrin signalling pathways (**Figures 8C, 8D, and S9C**). In line with this, genes involved in MAPK signal transduction and extracellular matrix (ECM) organisation are amongst the most significantly downregulated in Cabozantinib-treated PDOs (**Figure 8E; Supplementary Table 7**). The MAPK/ERK cascade is activated downstream of RTKs, including those targeted by Cabozantinib (reviewed by Pottier *et al.*^62^), and has been shown to modulate the expression of ECM components and integrins^63,64^ in addition to enhancing the binding affinity of integrins to the ECM through post-translational modifications^65^. Concomitantly, integrins can also signal through the MAPK/ERK axis upon ECM engagement^66^. As such, the downregulation of MAPK/ERK and integrin pathways observed in GEP-NET PDOs may reflect the direct inhibition of Cabozantinib-targeted RTKs, with this effect potentially being amplified through a positive feedback loop. Next, we examined the expression of key apoptotic regulators and found no significant change in the expression of anti-apoptotic BCL-2 family, apart from a slight decrease in *MCL1* (**Figure S9D**). On the other hand, we found elevated expression of *BCL2L11*, encoding the pro-apoptotic, BH3-only protein BIM (**Figure S9D**).

To verify our observations at the protein level, we performed Western blotting on PDOs following 24-hour treatment with Cabozantinib alone or in combination with APG-1252-M1. Consistent with the PDOs’ morphology, apoptosis, indicated by PARP cleavage, was observed with the combination treatment but not Cabozantinib alone (**Figures 8F, 8G, and S9E**). Furthermore, we found that p-ERK and p-FAK, activated immediately downstream of integrin-mediated matrix attachment, were downregulated in Cabozantinib-treated PDOs (**Figures 8F, 8G, and S9E**). This effect was further amplified in the Cabozantinib/APG-1252-M1 combination condition. Amongst the BCL-2 family, we observed negligible changes in BCL-xL protein levels and a modest decrease in MCL-1 protein levels in Cabozantinib-treated PDOs (**Figures 8F, 8G, and S9E**). Notably, increased BIM protein levels were induced by treatment with either Cabozantinib or APG-1252-M1 alone, and more strikingly by their combination (**Figures 8F, 8G, and S9E**). BIM is a pro-apoptotic BH3-only protein that is a pan-inhibitor of anti-apoptotic BCL-2 family proteins and a direct activator of BAX and BAK^67^. Furthermore, BIM exhibits a high binding affinity for MCL-1, in contrast to most other BH3-only proteins^68^. Altogether, our results suggest that Cabozantinib synergises with Pelcitoclax to promote apoptosis through a mechanism involving Pelcitoclax-mediated inhibition of the BCL-2 proteins BCL-xL and BCL-w, in addition to upregulation of the pro-apoptotic protein BIM resulting in the inhibition of MCL-1 and activation of apoptosis effector proteins (**Figure 8H**).

## Discussion

Patient-derived tumour organoids are a powerful model system for high-throughput drug screening and personalised therapy studies^28–32^. In this study, we established a protocol for the efficient and reproducible generation of GEP-NET PDOs from patients with diverse clinical characteristics. Our approach leverages the propensity of GEP-NET cells to spontaneously aggregate and promotes cell-cell interactions using chemically-defined hydrogel cups. Notably, unlike protocols used in previous studies^29,30,32^, our method does not require exogenous extracellular matrix (ECM) during PDO derivation. Moreover, our approach involves the direct seeding of freshly dissociated cells from patient tumour specimens into multi-well plates, without the need for passaging prior to drug treatment. We observed a high success rate of PDO derivation across all clinicopathological characteristics examined in this study, suggesting that our approach could yield sufficient material for high-throughput drug screening from individual NET specimens (**Figures 1E and 1F**). To assess the extent to which PDOs retain their molecular and phenotypic features under our culture conditions, we profiled their transcriptomes at two time points: week 1, when PDOs begin to form, and week 3, when drug treatments are typically initiated. We observed modest changes in gene expression over this period, predominantly involving immune cell-associated genes (**Figures S2A and S2B**). These observations are consistent with previous reports of alterations in the immune compartment of patient-derived tumour cultures, including those established from intact tumour fragments^31,69^. Further studies are needed to determine whether these transcriptional changes reflect alterations in cellular composition or changes in the transcriptional state of individual cell populations. Immunostaining of intact PDOs further demonstrated the preservation of characteristic NET markers, including INSM1 and SSTR2, as well as low Ki-67 expression, consistent with the low proliferative activity of low-grade NETs (**Figures 2E and S2D–F; Supplementary Videos 1–3**). To our knowledge, this is the largest PDO repository of low-grade, well-differentiated GEP-NETs reported to date. Patients with high-grade (G3) NETs and poorly-differentiated neuroendocrine carcinomas (NECs) are rarely indicated for surgery in our centre, and therefore, we did not derive high-grade NEN PDOs. However, the reported high success rates in establishing PDOs from higher-grade NENs^31–33^ suggest that our approach will likely also be applicable to these tumours.

Dysregulation of apoptosis is an established cancer hallmark and driver of therapeutic resistance^15^. It is increasingly recognised that dependence on specific anti-apoptotic proteins varies across cancer types and throughout tumour progression. Here, we characterised the expression of key regulators of intrinsic apoptosis using single-cell transcriptomic data from patients and examined whether their expression profiles were preserved in PDOs. Overall, we found that low-grade GEP-NETs expressed the apoptotic effectors *BAX* and *BAK1*, and the members of the BCL-2 family, with the notable exception of *BCL2* itself (**Figures 3B and S3A–C**). High BCL-2 protein expression has been reported in GEP-NECs^70^ and in aggressive neuroendocrine neoplasms originating in the lung and prostate^71,72^. Consistent with these observations, *BCL2* gene expression has been found to correlate positively with *MKI67* expression and to be associated with poor prognosis in a cohort of patients with GEP-NENs^73^, suggesting it may act as an anti-apoptotic factor in G3 GEP-NET and GEP-NEC. The expression profiles of key apoptotic regulators were preserved in the PDOs at both the transcript and protein levels and remained stable throughout the experimental period (**Figures 3D–F and S3D–F**). Together, these findings support the suitability of our PDO platform for investigating the regulation of apoptosis and therapeutic vulnerabilities to BH3-mimetics in low-grade GEP-NETs.

Although BH3-mimetics have transformed the treatment of several haematological malignancies, their potential in low-grade, well-differentiated GEP-NETs has remained largely unexplored. Here, using a large PDO repository, we demonstrate that the intrinsic apoptotic machinery is preserved in low-grade, well-differentiated GEP-NETs and remains susceptible to pharmacological modulation with BH3-mimetics. Our findings suggest that concurrent inhibition of BCL-w, BCL-xL, and MCL-1, by combining either Navitoclax or Pelcitoclax with the MCL-1 inhibitor S63845, is required to efficiently induce apoptosis in low-grade, well-differentiated GEP-NETs (**Figures 4, 5, S4, and S6**). Our results are consistent with previous studies showing that MCL-1 and other anti-apoptotic proteins in the BCL-2 family (BCL-2, BCL-w, and BCL-xL) preferentially bind overlapping but distinct subsets of pro-apoptotic proteins due to structural divergence^74^, enabling functional compensation and potentially necessitating the simultaneous inhibition of multiple anti-apoptotic proteins, including MCL-1, to trigger cell death. Furthermore, endogenous MCL-1 expression levels have been shown to substantially influence sensitivity to Venetoclax in haematological cancers and to Pelcitoclax in solid tumours^75,76^. Finally, increased dependence on MCL-1 is also a well-established mechanism of acquired resistance to BCL-2 inhibitors in haematological malignancies^77,78^ .

In our efforts to identify clinically relevant drug combinations, we found a robust synergy between Pelcitoclax, a well-tolerated BH3-mimetic, and current GEP-NET standard-of-care therapies, highlighting a novel combination therapy strategy with the potential to induce cell death and tumour shrinkage (**Figures 6, 7, S7, and S8**). In particular, we show that Cabozantinib, a clinically approved therapy for low-grade, well-differentiated GEP-NETs, sensitised PDOs to Pelcitoclax-mediated apoptosis. This sensitization was not mediated by downregulation of MCL-1 protein levels, but by increased levels of the pro-apoptotic protein BIM (**Figures 8 and S9**). BIM is both a pan-inhibitor of anti-apoptotic proteins of the BCL-2 family and a direct activator of the apoptosis effectors BAX and BAK^67^. As a result, the combination of Pelcitoclax with Cabozantinib results in inhibition of all members of the BCL-2 family and activation of apoptosis (**Figure 8H**).

Previous preclinical studies have shown efficacy when Pelcitoclax is combined with taxanes for gastric and lung cancers^21^, with Gemcitabine for nasopharyngeal carcinoma^79^ , and with Cabozantinib for hepatocellular carcinoma^80^. The first-in-human Phase I clinical trial included 50 patients with various solid tumours, including high-grade neuroendocrine small cell lung cancer, and demonstrated antitumour activity and good tolerability^21^. Similarly, a more recent study of 64 patients with advanced non-small cell lung cancer examined the combination of Pelcitoclax with the TKI Osimertinib, demonstrating a good safety profile and antitumour activity^81^. Our findings show that combining BH3-mimetics with standard-of-care therapies increases treatment efficacy in low-grade, well-differentiated GEP-NETs, providing a strong rationale for clinically evaluating Pelcitoclax in combination with Cabozantinib or other agents that similarly enhance apoptotic priming.

## Acknowledgements

We thank all members of the Michael and Andrews labs for their help and support throughout this study. We sincerely thank all patients who consented to donate samples to the Sunnybrook Biobank. We also appreciate the Sunnybrook Biobank and operating room staff for the logistical setup of the NEN Biobank and for NEN patient consent. We thank the LMMD PA team (Kathryn Greenall, Tanya Jorden, Peter Leventis, Laurel Obright, Morgan Smith, Laura Stewart, Alicia Ussling) for their contributions, which have made the Sunnybrook Biobank and this research possible. We thank Admera Health for assistance with RNA sequencing and data processing. We thank Dr. Yong Zeng for assistance with RNA-seq analysis and Dr. Aurel Perren for critically reviewing the manuscript.

## Author contributions

Z.Z.W., J.K., D.W.A., and I.P.M. designed the experiments and interpreted the results; H.T., S.S., J.H., D.W.A., and I.P.M. designed and coordinated the study; Z.Z.W. performed PDO establishment with help from N.K. and A.L.P., analysed single-cell and bulk RNA-seq data, and performed Western blotting with help from S.E.S.; P.U.L. performed the PDO drug treatments and confocal imaging with help from J.K., B.B.L., and A.L.P.; J.K. developed the pipeline for cell death classification and quantification; W.S. performed the immunostaining experiments with help from R.C.; S.E.S. and R.C. coordinated patient consent with help from A.M. and T.K.; J.H. and C.L. identified and enrolled patients in the study; A.M. and. T.K. facilitated sample collection and distribution with help from S.E.S. and R.C.; Z.Z.W., J.K., D.W.A., and I.P.M. wrote the manuscript and prepared the figures with contribution from all authors.

## Supplementary Figure Legends

**Supplementary Figure S1.**
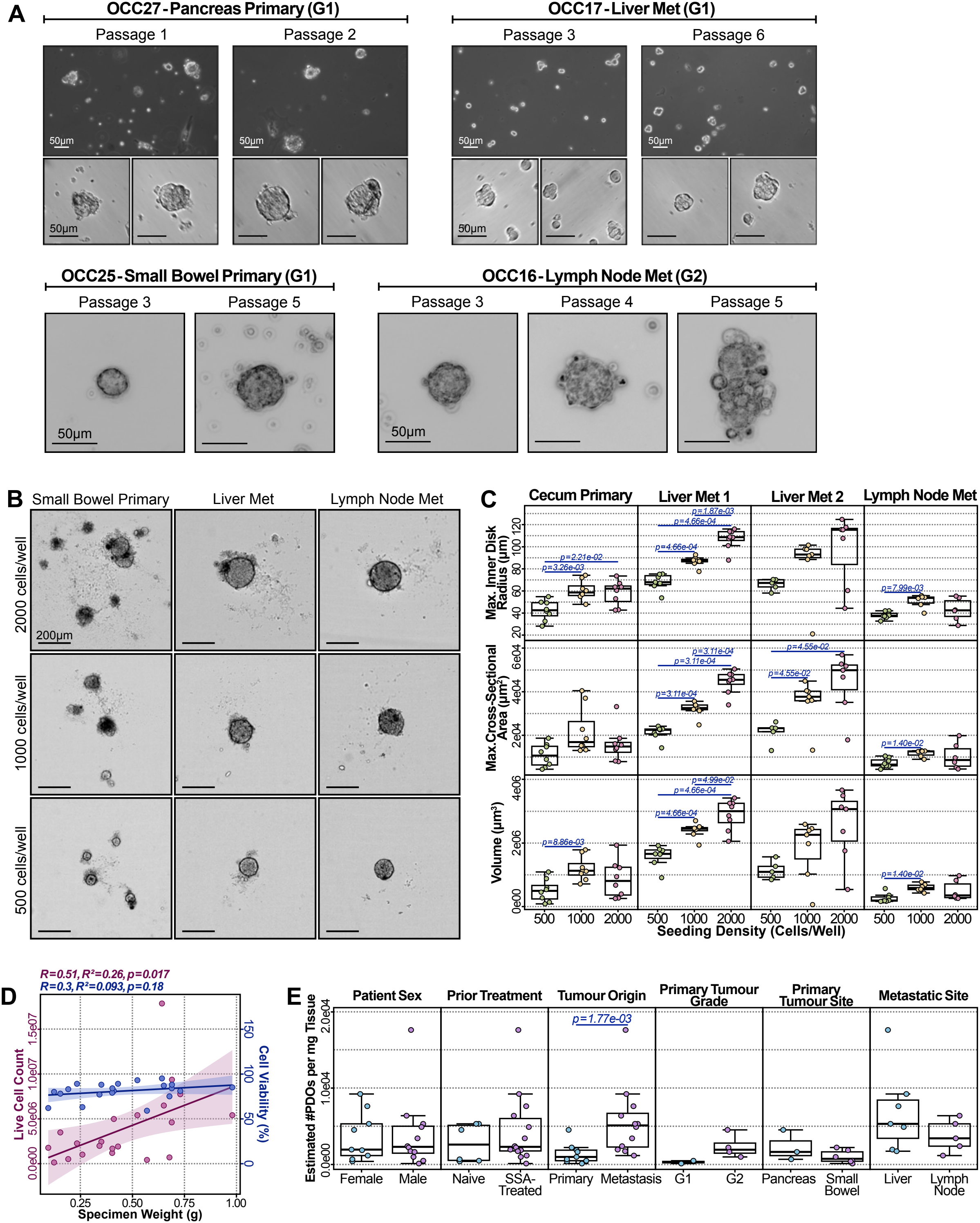
Optimisation of PDO establishment in 384-well plates. (A) Representative brightfield confocal images of PDOs established in 6-well plates at different passage numbers. Scale bar, 50 μm. (B) Representative brightfield confocal images of 3-week-old PDOs generated in 384-well plates from varying seeding densities. Scale bar, 200 μm. (C) Box plot of PDO inner radius, cross-sectional area, or volume at different seeding densities, 3 weeks post-seeding in 384-well plates. Statistical comparison was performed using Wilcoxon rank-sum test. (D) Correlation between number (red) or proportion (blue) of viable cells after tumour digestion and corresponding initial weight of the specimen. Correlation was assessed using Pearson’s correlation coefficient. (E) Box plot showing number of PDOs that can be derived from 1 mg of tissue, at a density of 1,000 cells per PDO, stratified by sample clinicopathological characteristics. Statistical comparison was performed using Wilcoxon rank-sum test.

**Supplementary Figure S2.**
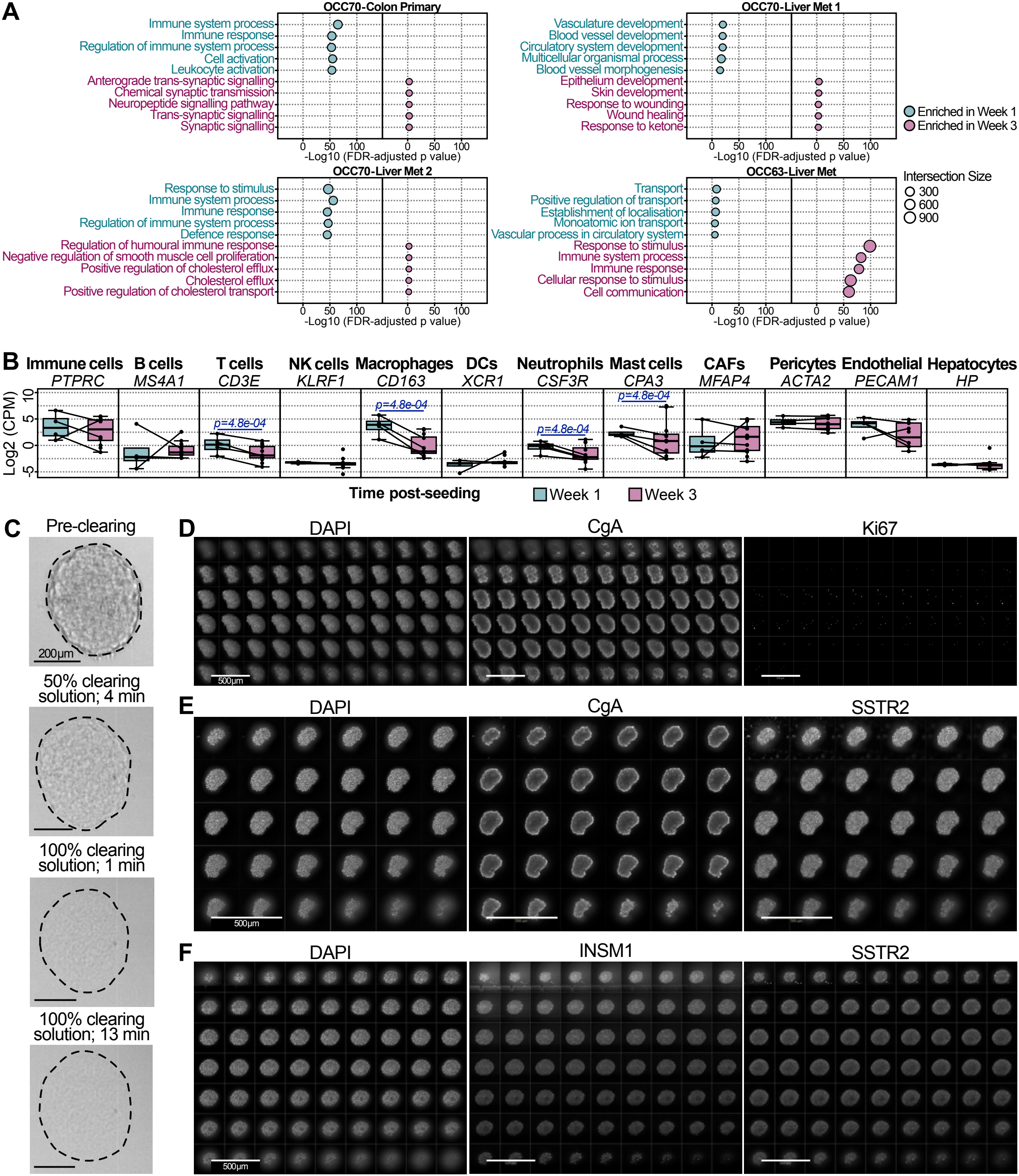
Transcriptomic and immunochemical characterisation of PDOs in culture. (A) Dot plot showing the top 5 gene sets from Gene Ontology Biological Processes database enriched in matched week 1 and week 3 PDOs. (B) Box plot of microenvironmental gene expression in PDOs 1 or 3 weeks after establishment. Each point represents one sample, averaged across 3 technical replicates. Matched samples are connected by straight lines. Statistical comparison was performed using Wilcoxon signed-rank test. (C) Representative brightfield confocal images of PDOs treated with different concentrations of clearing solution for different times. Scale bar, 200 μm. (D–F) Representative Z-stack images of PDOs stained with neuroendocrine markers (CgA, SSTR2, and INSM1), the proliferation marker Ki-67, and DAPI. Scale bar, 500 μm.

**Supplementary Figure S3.**
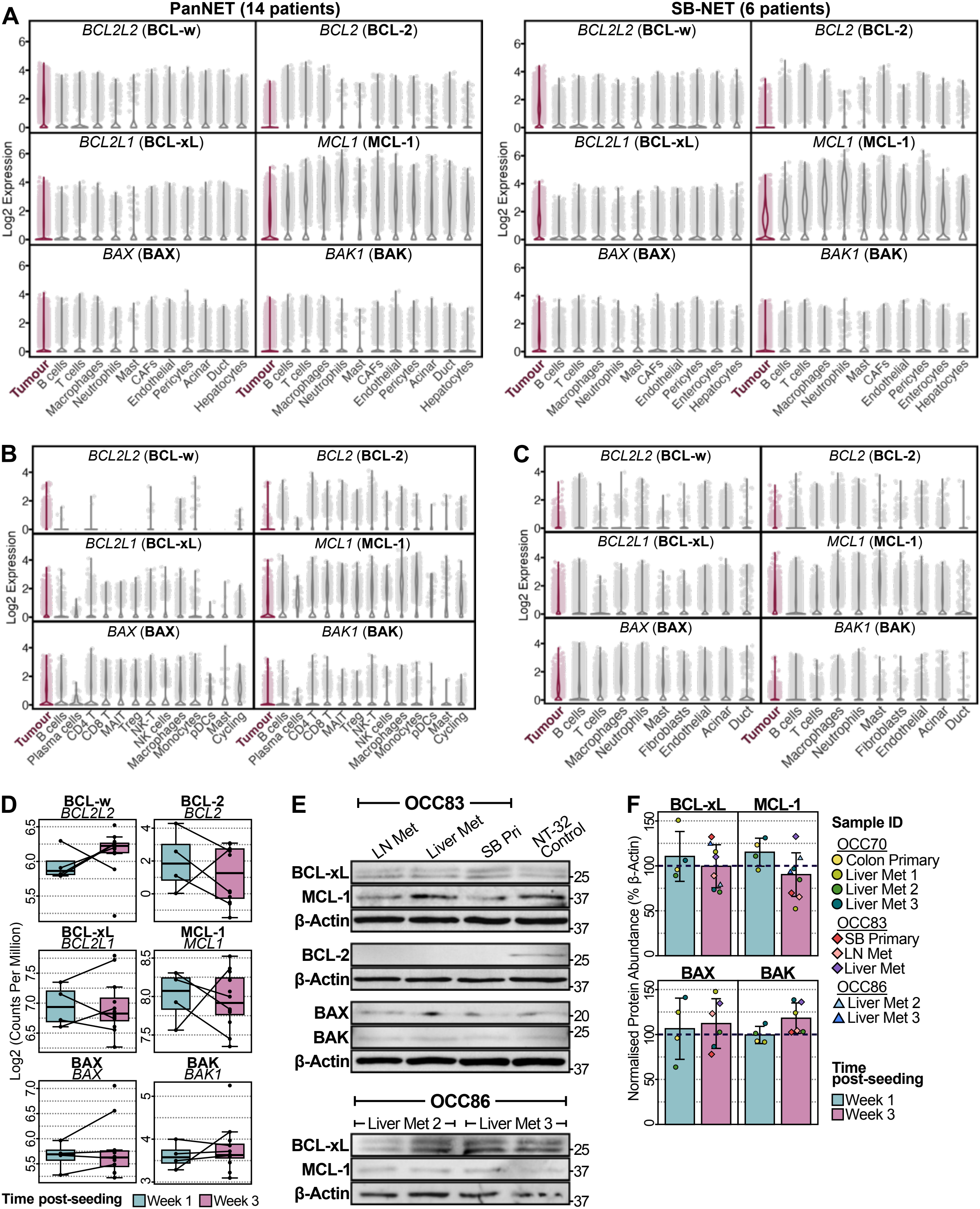
Gene and protein expression levels of major regulators of apoptosis in human patient samples and PDOs. (A) Violin plot of apoptotic gene expression in PanNET and SB-NET patients, stratified by cell type. scRNA-seq data was generated by our lab. (B) Violin plot of apoptotic gene expression in PanNET and SB-NET patients (n = 4), stratified by cell type. scRNA-seq data from Hoffman *et al.* (2023). (C) Violin plot of apoptotic gene expression in PanNET patients (n = 24), stratified by cell type. scRNA-seq data from Ye *et al.* (2024). (D) Box plot of apoptotic gene expression in PDOs 1 or 3 weeks after establishment. Each point represents one sample, averaged across 3 technical replicates. Matched samples are connected by straight lines. Statistical comparison was performed using Wilcoxon signed-rank test. (E) Western blot images of apoptotic proteins in additional PDOs 1 or 3 weeks after establishment. NT-32 PanNEC cell line was used as positive control. (F) Bar plot of normalised protein abundance in week 1 or week 3 PDOs. Protein levels were normalised to β-Actin. Data is presented as mean ± SD across all samples. Each point represents one sample.

**Supplementary Figure S4.**
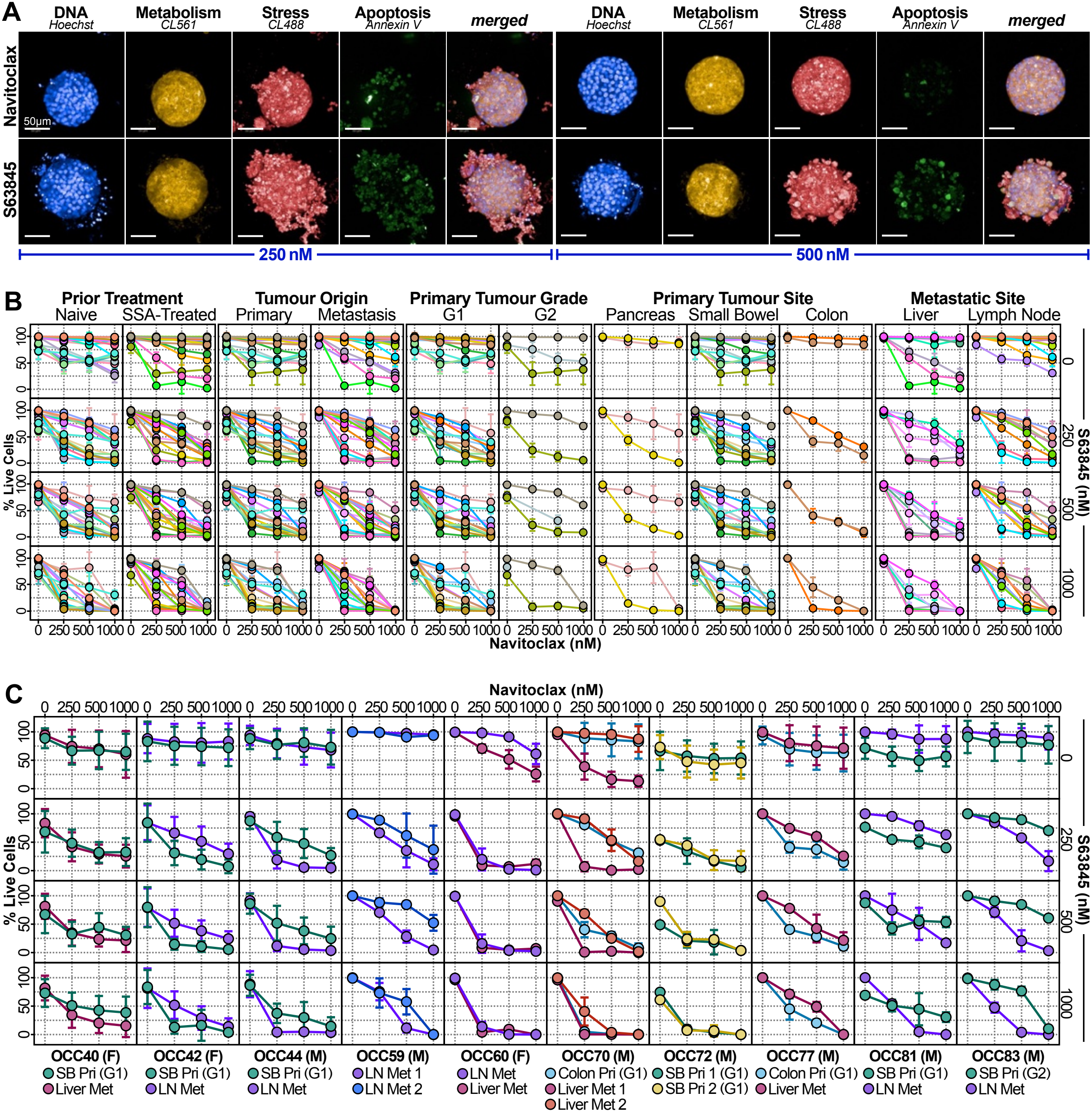
Extended data of PDO treatment with Navitoclax and S63845. (A) Representative endpoint confocal images of PDOs treated with 250 or 500 nM of Navitoclax or S63845 alone. PDOs were stained with Hoechst for DNA content, ChromaLive dye for metabolic activity and stress, and fluorescently labelled Annexin V for apoptosis. Images were collected as z-stacks at 2 µm intervals, and the maximum projection across all planes is shown. Scale bar, 50 μm. (B) Response curves of individual PDOs at endpoint following treatment with varying doses of Navitoclax and S63845, stratified by tumour clinical characteristics. Data is presented as mean ± SD across 3 or 4 technical replicates per sample at each dose combination. (C) Response curves of matched samples from 10 patients treated with varying doses of Navitoclax and S63845. Data is presented as mean ± SD across 3 or 4 technical replicates per sample at each dose combination.

**Supplementary Figure S5.**
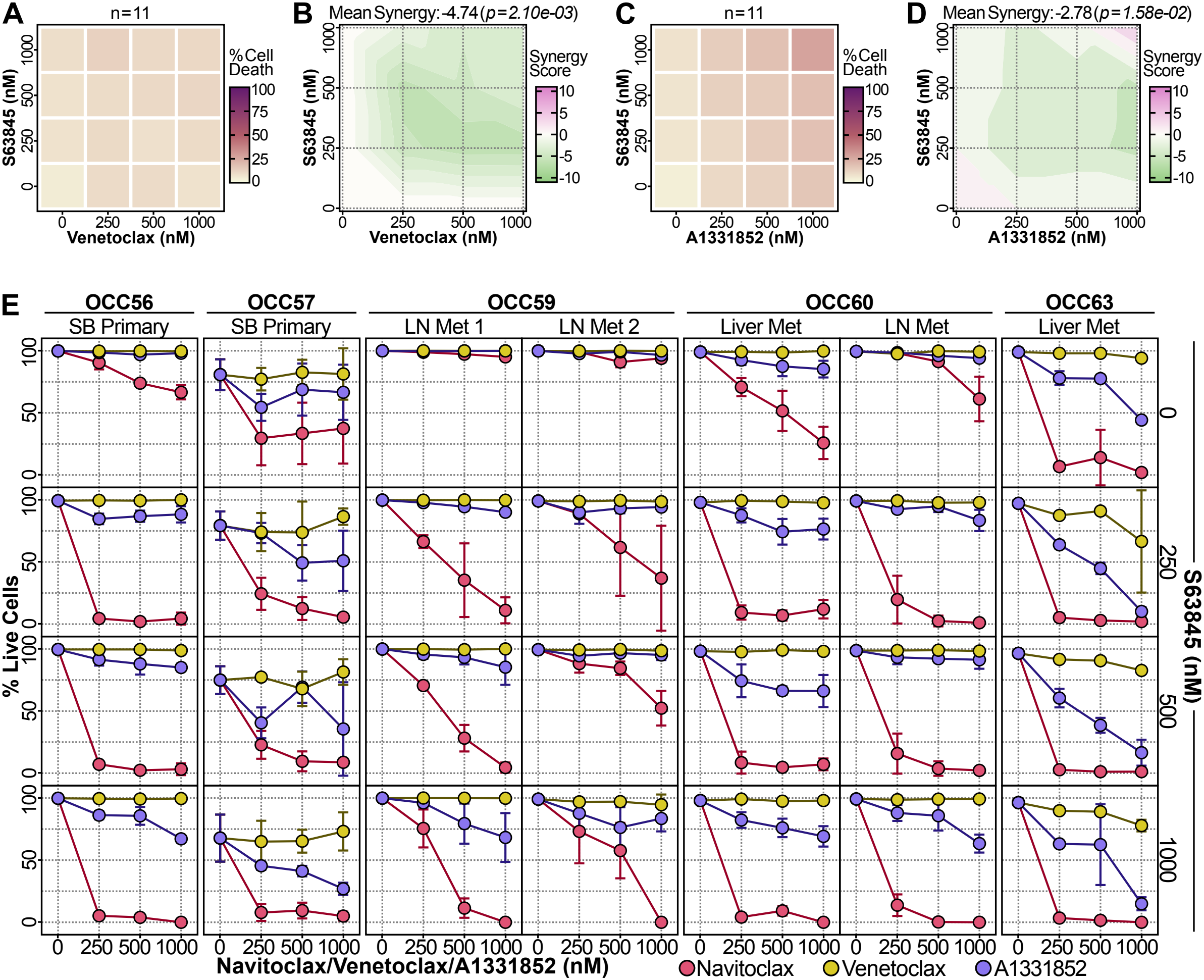
Treatment of GEP-NET PDOs with BCL-2 or BCL-xL specific inhibitors. (A) Heatmap of cell death per PDO at endpoint following treatment with varying doses of Venetoclax and S63845, averaged across all samples tested (n = 11). (B) Interpolated contour plot of Zero Interaction Potency (ZIP) synergy score between Venetoclax and S63845 across all samples tested. (C) Heatmap of cell death per PDO at endpoint following treatment with varying doses of A1331852 and S63845, averaged across all samples tested (n = 11). (D) Interpolated contour plot of Zero Interaction Potency (ZIP) synergy score between A1331852 and S63845 across all samples tested. (E) Response curves of matched samples treated with Navitoclax, Venetoclax, or A1331852 with S63845 at varying doses. Data is presented as mean ± SD across 3 or 4 technical replicates per sample at each dose combination.

**Supplementary Figure S6.**
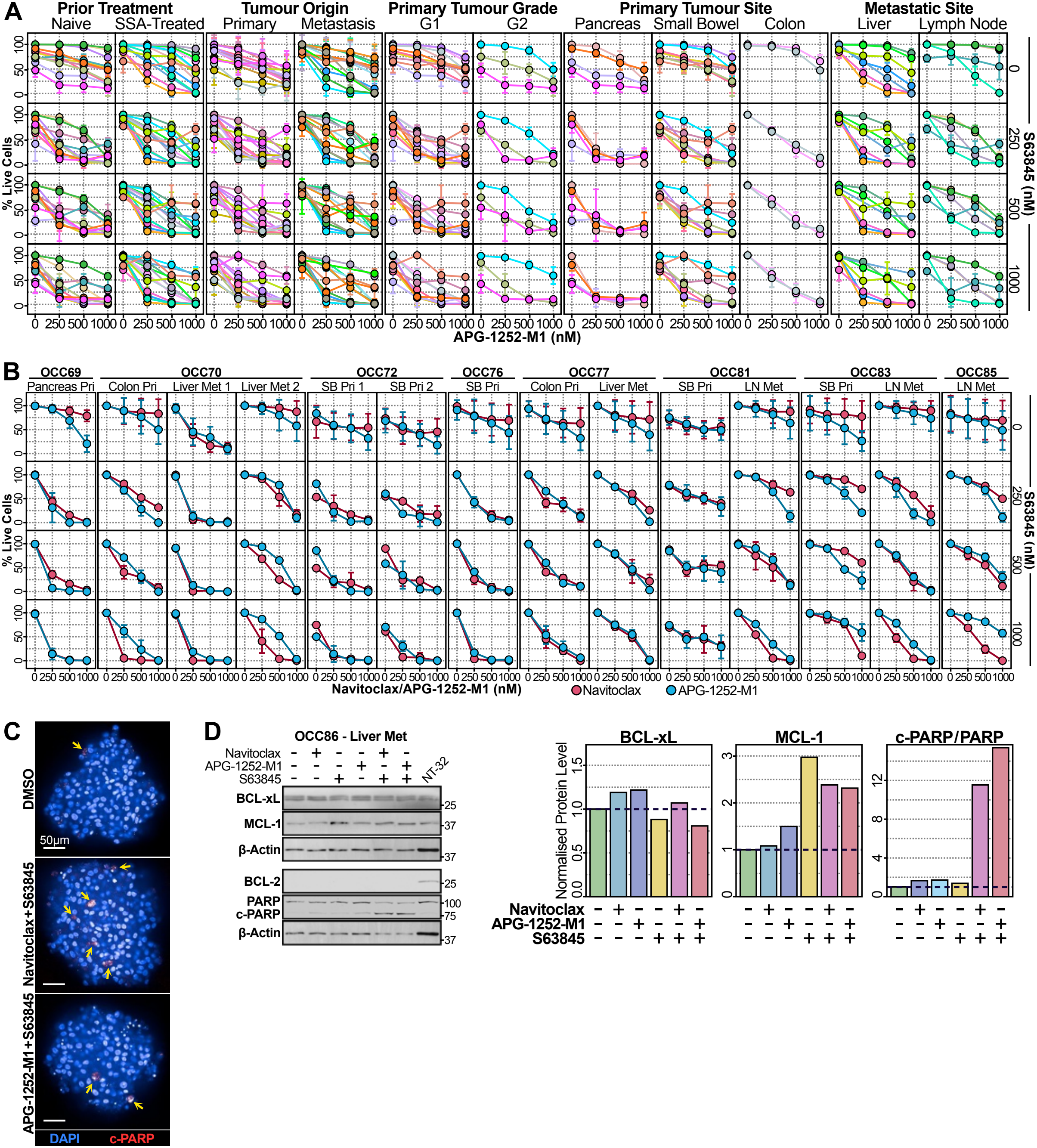
Extended data of PDO treatment with APG-1252-M1 and S63845. (A) Response curves of individual PDOs at endpoint following treatment with varying doses of APG-1252-M1 and S63845, stratified by tumour clinical characteristics. Data is presented as mean ± SD across 3 or 4 technical replicates per sample at each dose combination. (B) Response curves of matched samples treated with Navitoclax or APG-1252-M1 with S63845 at varying doses. Data is presented as mean ± SD across 3 or 4 technical replicates per sample at each dose combination. (C) Representative confocal immunofluorescence images of PDOs treated with vehicle or a combination of BH3-mimetics at 500 nM for 24 hours. PDOs were fixed, cleared, and stained for cleaved PARP. Images were collected as z-stacks at 2 µm intervals, and one representative plane is shown for each condition. Positively staining cells are highlighted. Scale bar, 50 μm. See Supplementary Videos 8–10. (D) Western blot and quantification of BCL-2 protein levels and ratio of cleaved to full-length PARP in one additional sample treated with vehicle, single BH3-mimetics, or combinations at 500 nM for 24 hours. NT-32 PanNEC cell line was used as control. Normalised protein levels to β-Actin were compared to those in vehicle-treated PDOs.

**Supplementary Figure S7.**
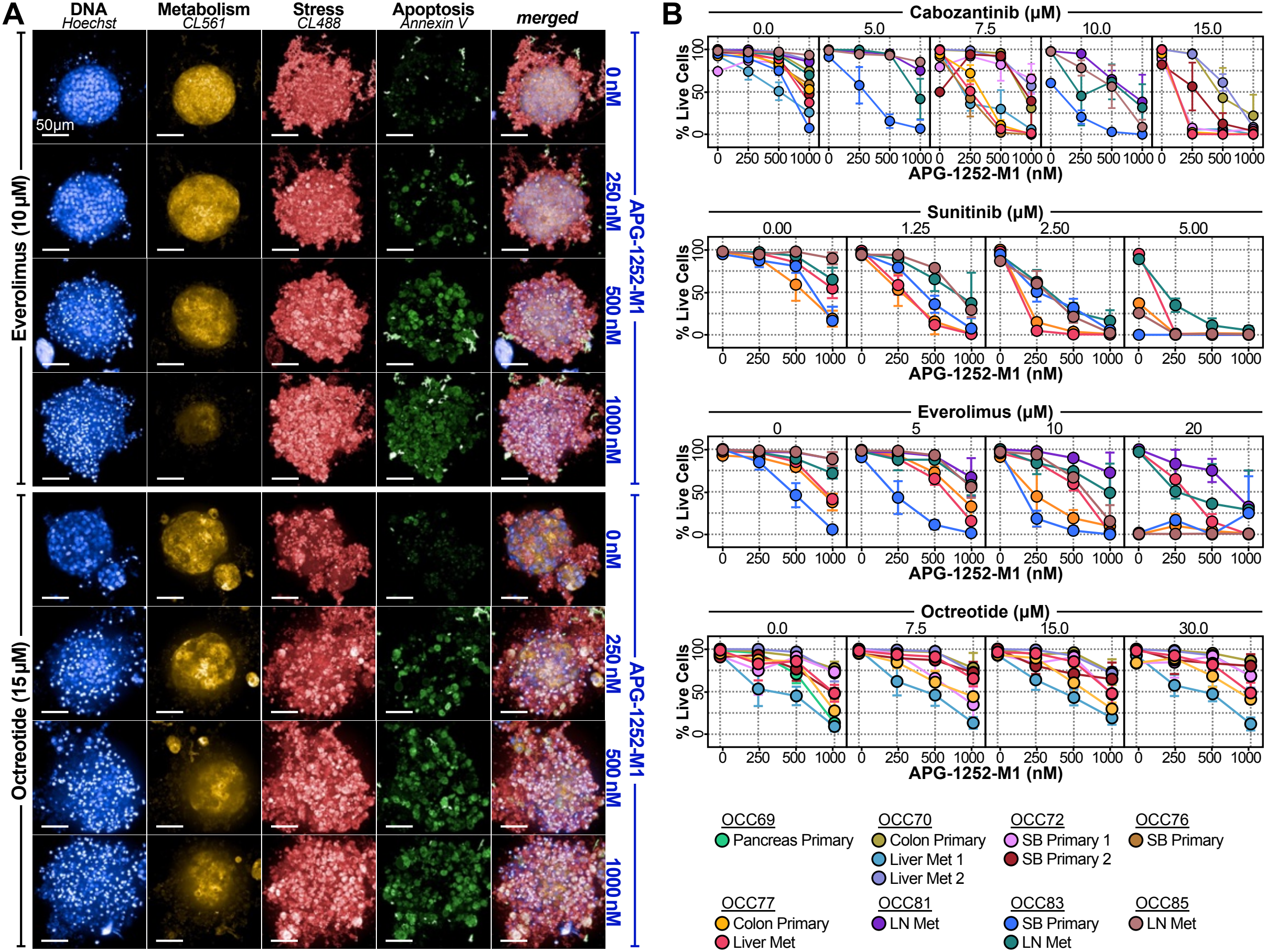
Extended data of PDO treatment with APG-1252-M1 and GEP-NET standard-of-care. (A) Representative endpoint confocal images of PDOs treated with Everolimus or Octreotide, alone or in combination APG-1252-M1 at varying doses. PDOs were stained with Hoechst for DNA content, ChromaLive dye for metabolic activity and stress, and fluorescently labelled Annexin V for apoptosis. Images were collected as z-stacks at 2 µm intervals, and the maximum projection across all planes is shown. Scale bar, 50 μm. (B) Response curves of individual PDOs at endpoint following treatment with varying doses of APG-1252-M1 and Cabozantinib, Sunitinib, Everolimus, or Octreotide. Data is presented as mean ± SD across 3 or 4 technical replicates per sample at each dose combination.

**Supplementary Figure S8.**
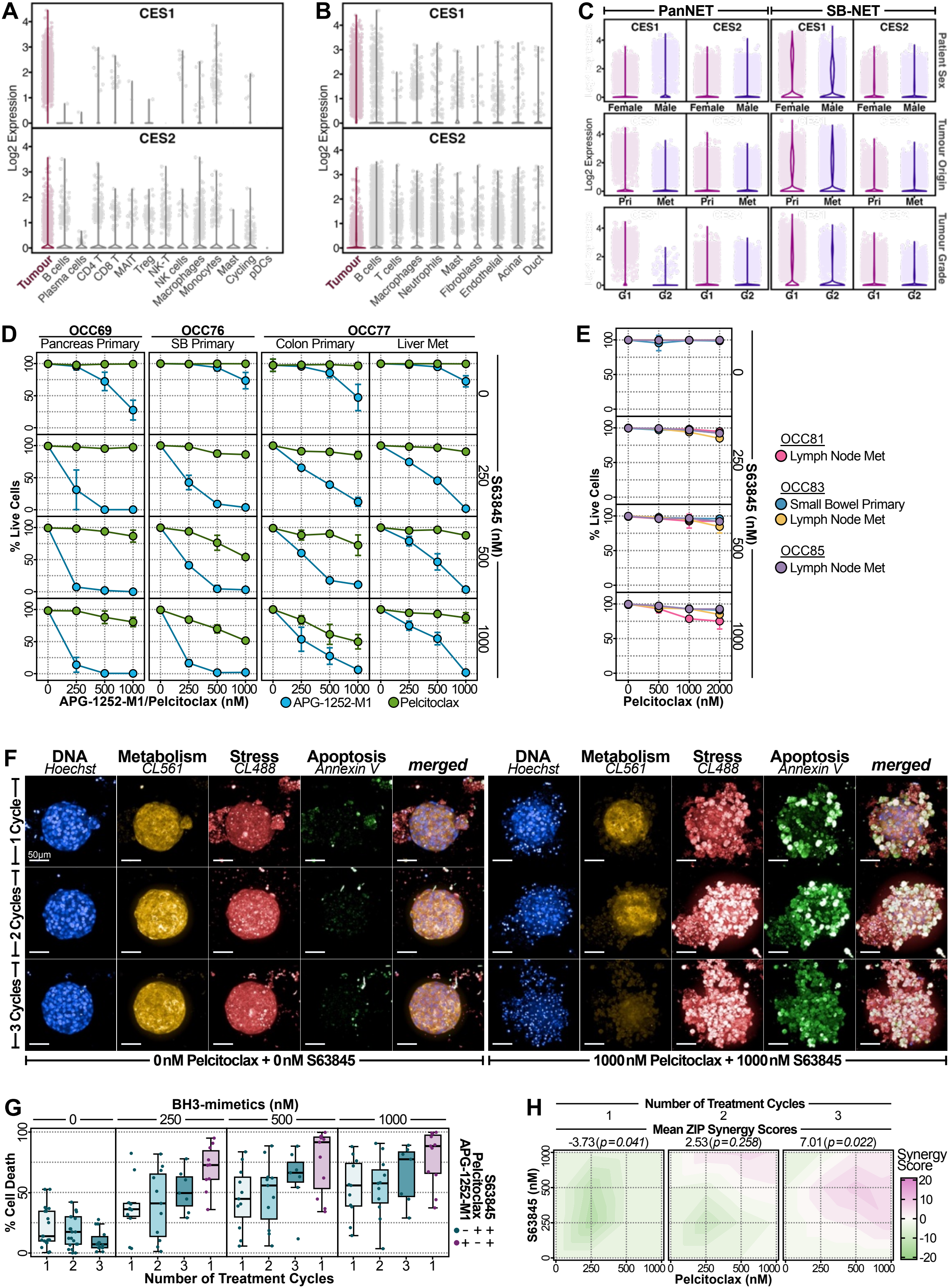
Prolonged treatment with Pelcitoclax prodrug and S63845 induces apoptosis in GEP-NET PDOs. (A) Violin plot of *CES1* and *CES2* gene expression in PanNET and SB-NET patients (n = 4), stratified by cell type. scRNA-seq data from Hoffman *et al.* (2023). (B) Violin plot of *CES1* and *CES2* gene expression in PanNET and SB-NET patients (n = 24), stratified by cell type. scRNA-seq data from Ye *et al.* (2024). (C) Violin plot of *CES1* and *CES2* gene expression in tumour cells from PanNET and SB-NET patients, stratified by clinical characteristics. scRNA-seq data was generated by our lab. (D) Response curves of matched samples treated with APG-1252-M1 or Pelcitoclax with S63845 at varying doses for 1 cycle. Data is presented as mean ± SD across 3 or 4 technical replicates per sample at each dose combination. (E) Response curves of individual PDOs at endpoint following treatment with varying doses of Pelcitoclax and S63845 for 1 cycle. Data is presented as mean ± SD across 3 or 4 technical replicates per sample at each dose combination. (F) Representative endpoint confocal images of PDOs treated with vehicle or a combination of Pelcitoclax and S63845 for 1, 2, or 3 cycles. PDOs were stained with Hoechst for DNA content, ChromaLive dye for metabolic activity and stress, and fluorescently labelled Annexin V for apoptosis. Images were collected as z-stacks at 2 µm intervals, and the maximum projection across all planes is shown. Scale bar, 50 μm. (G) Box plot of cell death per PDO at endpoint following treatment with varying doses of Pelcitoclax and S63845 for 1, 2, or 3 cycles. Each point represents one sample, averaged across 3 or 4 technical replicates. (H) Interpolated contour plot of Zero Interaction Potency (ZIP) synergy score between Pelcitoclax and S63845 for 1, 2, or 3 treatment cycles, averaged across all samples tested for each condition (n = 14).

**Supplementary Figure S9.**
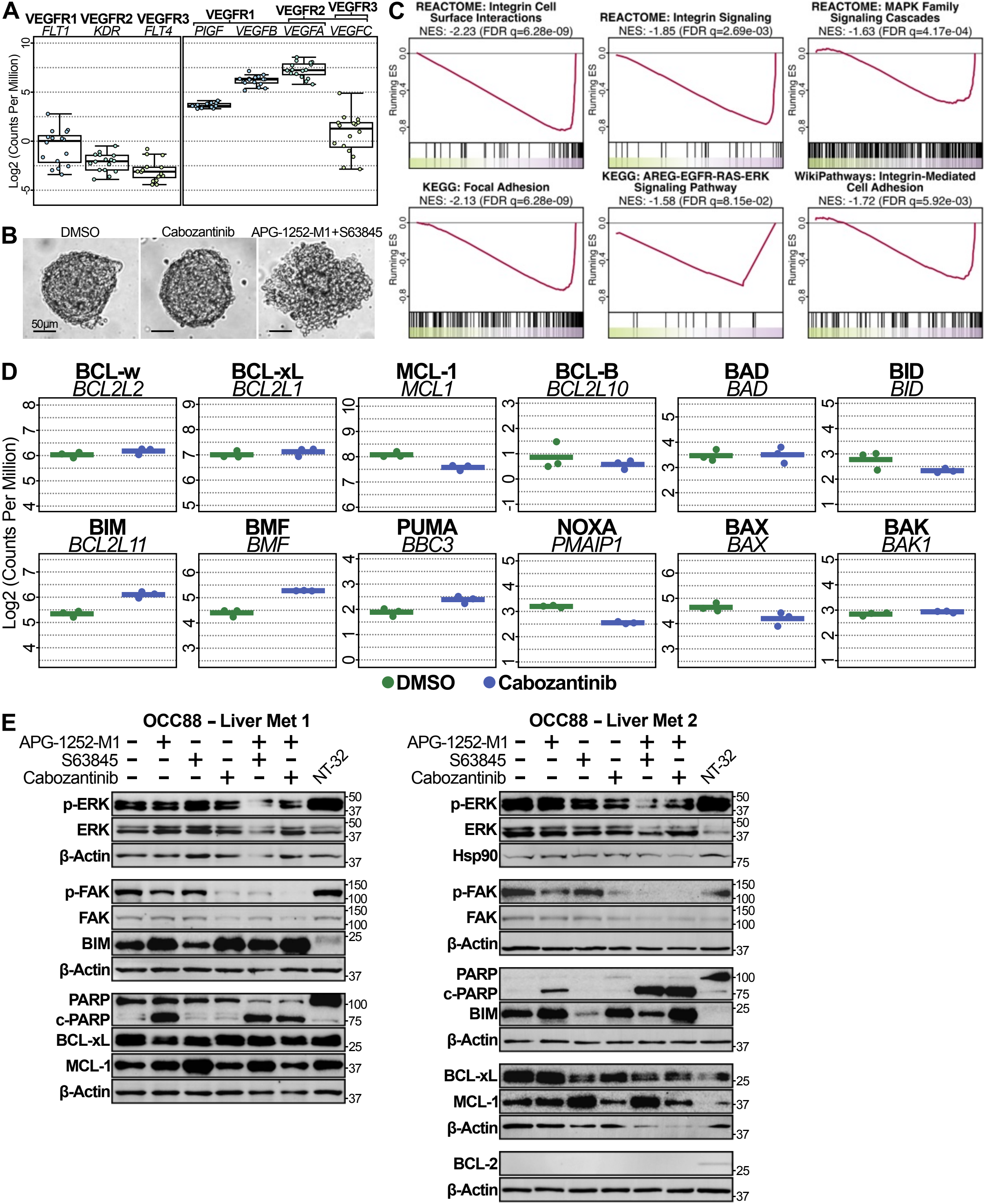
Characterisation of Cabozantinib-mediated apoptotic priming of GEP-NET PDOs. (A) Box plot of receptor tyrosine kinase (RTK) and their respective ligand gene expression in PDOs 3 weeks after establishment. Each point represents one sample, averaged across 3 technical replicates. (B) Representative brightfield confocal images of PDOs treated with vehicle, Cabozantinib (15 μM), or a combination of APG-1252-M1 and S63845 (500 nM each) for 24 hours. Scale bar, 50 μm. (C) GSEA plots of additional integrin- and MAPK-related gene sets significantly downregulated in Cabozantinib-treated PDOs. (D) Dot plot of apoptotic gene expression in Cabozantinib- and vehicle-treated PDOs. Each point represents one technical replicate, and bars represent averages across 3 replicates for each condition. Each panel is set to a range of ± 2 × log_2_ of the average expression values in the vehicle-treated condition. (E) Representative Western blots of full-length and cleaved PARP, phospho- and total FAK, phospho- and total ERK, BIM, BCL-xL, and MCL-1 in PDOs treated with vehicle, APG- 1252-M1 (500 nM), S63845 (500 nM), and/or Cabozantinib (15 μM) for 24 hours. NT-32 PanNEC cell line was used as control.

## Supplementary Videos Legends

**Supplementary Videos 1–3:** Representative confocal z-stack videos of 3-week-old PDOs following multiplex immunofluorescence staining for chromogranin A, Ki-67, SSTR2, and INSM1 after clearing, with DAPI counterstaining for nuclear visualisation.

**Supplementary Video 4:** Representative confocal z-stack video of a 3-week-old PDO following immunofluorescence staining for MCL-1 after clearing, with DAPI counterstaining for nuclear visualisation.

**Supplementary Videos 5–7:** Representative confocal z-stack videos of PDOs treated with vehicle or a combination of BH3-mimetics at 500 nM for 24 hours. PDOs were fixed, cleared, and stained for cleaved Caspase-3 with DAPI counterstaining for nuclear visualisation.

**Supplementary Videos 8–10:** Representative confocal z-stack videos of PDOs treated with vehicle or a combination of BH3-mimetics at 500 nM for 24 hours. PDOs were fixed, cleared, and stained for cleaved PARP with DAPI counterstaining for nuclear visualisation.

## Supplementary Table Legends

**Supplementary Table 1:** Clinicopathological characteristics of tumours used to establish PDOs.

**Supplementary Table 2:** Processed RNA-seq data (Log2CPM) of PDOs 1 or 3 weeks post-seeding.

**Supplementary Table 3:** Results of differential expression analysis between 1- and 3-week-old PDOs.

**Supplementary Table 4:** Output of synergy analysis between Navitoclax, Venetoclax, A1331852, or APG-1252-M1 and S63845.

**Supplementary Table 5:** Output of synergy analysis between Pelcitoclax and S63845 for 1, 2, or 3 treatment cycles.

**Supplementary Table 6:** Processed RNA-seq data (Log2CPM) of PDOs treated with vehicle or 15 μM Cabozantinib for 24 hours.

**Supplementary Table 7:** Results of differential expression analysis between PDOs treated with vehicle or 15 μM Cabozantinib for 24 hours.

